# A YeaG–YeaH–YcgB pathway degrades cytoplasmic proteins spared by canonical proteases in nitrogen-starved *Escherichia coli*

**DOI:** 10.64898/2026.12.04.771428

**Authors:** Wessley Ferguson, Ananya Solanki, Edward R. Cruz, Thomas J. Silhavy, Martin Wühr

## Abstract

Nitrogen-starved *Escherichia coli* degrades much of its cytoplasmic proteome, likely to generate amino acids for new proteins, yet about 40% of this degradation persists without the proteases ClpP, Lon and HslV; a major degradation pathway remained to be discovered. Among tested candidate peptidases and unfoldases induced at the onset of starvation, deletion of *yeaG* severely impaired new protein synthesis in starved cells. Isotope labeling in nitrogen-limited chemostats showed that deleting *yeaG*, or mutating its predicted ATPase site, stabilizes cytoplasmic proteins. Co-evolution identified YcgB and YeaH as its partners; deleting either reproduces both phenotypes. The YeaG–YeaH–YcgB pathway and the three canonical proteases degrade largely distinct sets of proteins, and together they account for about 90% of turnover. Substrates of the new pathway are well folded, with four-fold less predicted disorder than those of the canonical proteases, and include many metabolic enzymes. Cells hold about one YeaH and half a YcgB per six YeaG, consistent with a hexameric ring carrying at most one of each, and four near-invariant YcgB residues form a predicted metal site that could catalyze proteolysis. We propose that YeaG unfolds proteins that a peptidase, possibly YcgB linked by YeaH, cleaves. The three proteins occur together in twelve bacterial phyla and in archaea, suggesting that this route for degrading folded proteins is widespread.

## Introduction

Nitrogen limitation forces *Escherichia coli* to redirect resources away from growth and toward survival. Two regulatory programs drive that shift. In the nitrogen regulation (Ntr) response, the sensor kinase NtrB and the response regulator NtrC act with σ^54^/RpoN to induce ammonium transport, nitrogen assimilation, and the use of alternative nitrogen sources (Zimmer *et al*, 2000). In the stringent response, (p)ppGpp synthesized primarily by RelA suppresses growth-associated transcription and alters competition among sigma factors for RNA polymerase (Brown *et al*, 2014). Together these programs account for how the cell reprograms gene expression once nitrogen becomes scarce (Switzer *et al*, 2018a).

They do not account for what becomes of the protein the cell already holds. The pre-existing proteome is the largest intracellular reservoir of organic nitrogen available to a starving cell (Reitzer, 2003), and its regulated breakdown would serve both proteome remodeling and the recovery of amino acids for new synthesis.

Classical physiology established that this breakdown is under physiological control. In *E. coli* pre-labeled with [^14^C]valine, bulk protein is degraded at about 0.6% per hour during balanced exponential growth but at 2.5 to 5% per hour once ammonium, phosphate, magnesium or glucose is withdrawn, and the increase is triggered by a fall in growth rate rather than by growth arrest (Willetts, 1967a, 1967b). The protein mobilized is not the short-lived fraction that turns over during growth: in growing cells roughly 5% of newly made protein is degraded with a half-life near 13 min while the remainder is comparatively stable, whereas under starvation at least 35% of total cell protein can be degraded, with no preference for newly synthesized protein (Willetts, 1967b).

Using ^15^N labeling with TMTproC quantitation in nitrogen-limited chemostats, we found that roughly 43% of the quantified proteome is actively degraded, and that the effect is concentrated in one compartment: at least 56% of cytoplasmic proteins are actively degraded, against 13% of membrane and 4% of periplasmic proteins (Gupta *et al*, 2024). Carbon and phosphate limitation elicit a much smaller response, near 15% of the proteome, although what degradation does occur remains enriched in the cytoplasm.

Cytoplasmic protein quality control and regulated proteolysis in *E. coli* are attributed to a small set of ATP-dependent systems, ClpXP, ClpAP, Lon, HslUV, and the membrane-bound FtsH, which recognize substrates through degrons, exposed hydrophobic surfaces, or other structural features, and which show partial redundancy while retaining distinct preferences (Sauer & Baker, 2011; Mahmoud & Chien, 2018).

The genetics indicate that these systems do not account for the response. Deletion of *clpP*, *lon*, or *hslV* individually fails to abolish it, and 40% of the degradation flux persists in a Δ*clpP* Δ*lon* Δ*hslV* triple knockout (Gupta *et al*, 2024). FtsH is harder to assess, because loss of FtsH disrupts lipid homeostasis and compromises viability. The standard workaround is the Δ*ftsH sfhC21* strain, in which the FabZ L85P substitution restores viability (Ogura *et al*, 1999). This strain grows too slowly in minimal medium and washes out of the chemostat. In batch culture, nitrogen-starvation-induced cytoplasmic degradation persists in that background, and the proteins degraded in the triple knockout overlap minimally with known FtsH substrates (Gupta *et al*, 2024). We therefore argued that either FtsH contributes far more than is currently believed, or a mechanism that has not yet been described degrades cytoplasmic protein during nitrogen starvation (Gupta *et al*, 2024).

Such a mechanism would most likely involve an unfoldase, because most cytoplasmic proteins are folded. In the canonical systems, AAA+ unfoldase domains or subunits use ATP hydrolysis to unfold a substrate and translocate it into a sequestered proteolytic chamber (Snider *et al*, 2008; Khan *et al*, 2022). An unfoldase could also act together with a separate peptidase: one of the many *E. coli* peptidases with no assigned physiological substrate, or a protein not annotated as a peptidase at all.

Here, we profile the proteome across the transition into nitrogen starvation, ask which candidate peptidases and unfoldases are induced at the onset of starvation, and test the nominees genetically. This search converges on YeaG, which is induced within an hour of growth arrest. YeaG is annotated as a serine/threonine kinase (Fischer *et al*, 1996; Figueira *et al*, 2015), and its expression increases in stationary phase and under low pH, sulfur limitation, high osmolarity and nitrogen starvation (Weber *et al*, 2005; Tani *et al*, 2002; Gyaneshwar *et al*, 2005; Figueira *et al*, 2015). It is also needed for survival of sustained nitrogen starvation (Figueira *et al*, 2015) and was recently shown to be required for starvation-induced protein degradation under carbon starvation (Manzanarez *et al*, 2026). We show that YeaG is required for cytoplasmic protein turnover during nitrogen starvation; that two substitutions in its ATPase module each reproduce the deletion; that it acts with two further proteins, YeaH and YcgB, identified by co-evolution and each required for the same turnover; and that per-protein half-lives in nitrogen-limited chemostats show that this pathway and the canonical proteases degrade largely different sets of proteins. We propose a model in which YeaG acts as a AAA+ unfoldase and a peptidase degrades the unfolded product, with YcgB, linked to YeaG by YeaH, as the candidate.

## Results

### A quantitative proteomic time course nominates proteins for their role in adaptation to nitrogen starvation

We wanted to characterize how the proteome changes upon nitrogen starvation. We grew wild-type *E. coli* NCM3722 in minimal medium containing a limiting concentration of ammonium chloride, in three biological replicate cultures, analyzed each at 18 time points between 3 and 24 h and quantified the time points of a culture as one TMTpro 18-plex by synchronous-precursor-selection MS3 with real-time search (Fig. 1A; Erickson *et al*, 2019; Schweppe *et al*, 2020). This yielded 2,580 proteins quantified in all three replicates (Supplementary Table S1). Growth ceased abruptly at 6.25 h in all three cultures, which we take as the onset of nitrogen starvation (Fig. 1A); by then the canonical Ntr markers GlnA, GlnK, AmtB, GlnG, AstA and AstC had risen more than 0.5 log₂ units above their pre-onset baseline (Supplementary Fig. S1C; Supplementary Table S1). The proteome then changed broadly, in both directions and by degrees rather than through a few large changes (Supplementary Fig. S1D). Known regulons responded as expected, and the trajectories separated into a fast, nitrogen-specific response and a slower general stress response (Supplementary Fig. S1A–C).

**Figure 1.**
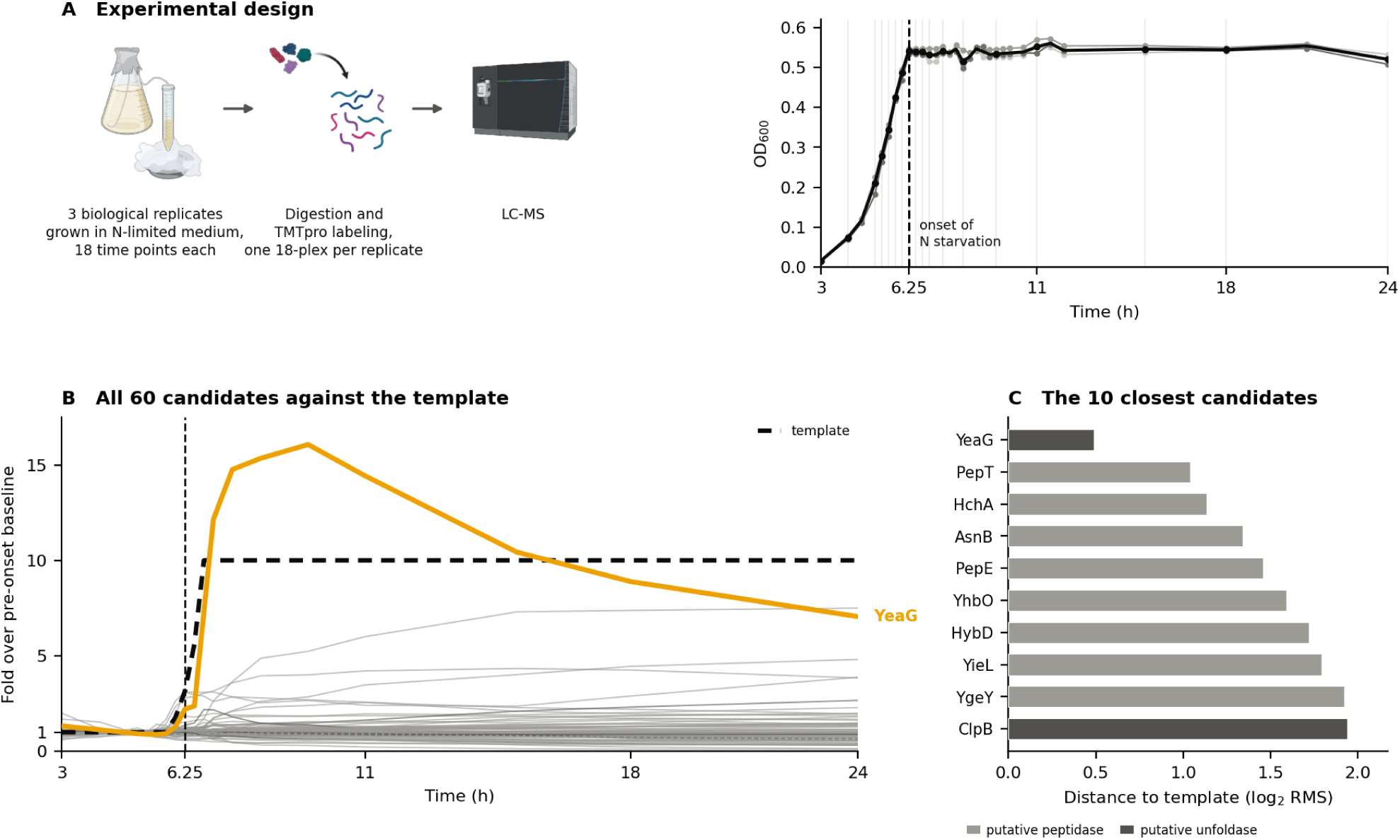
Proteome remodeling during nitrogen starvation nominates YeaG as a candidate degradation factor. (**A**) Experimental design. Wild-type *E. coli* was grown with limiting ammonium in three parallel cultures, and each was analyzed at 18 time points between 3 and 24 h after inoculation (gray lines) as one TMTpro 18-plex. Growth curves, OD₆₀₀ of the cultures (gray) and their mean (black). (**B**) The quantified candidate peptidases and unfoldases, as fold change over the pre-onset baseline (3–5.75 h). Dashed line, the induction template; dashed vertical, growth arrest at 6.25 h. (**C**) The ten candidates closest to the template, by root-mean-square deviation in log₂ units; putative peptidases in light gray, putative unfoldases in dark gray.

### Induction at the onset of nitrogen starvation and a β-galactosidase screen both single out YeaG among candidate peptidases and unfoldases

A machine that degrades cytoplasmic protein specifically during nitrogen starvation should be built when starvation begins and should stay built. We therefore scored protein trajectories against an idealized induction template: flat before starvation, rising at its onset, and sustained thereafter (Fig. 1B). We applied it to 70 putative cytoplasmic peptidases and unfoldases, of which 60 were quantified here (Fig. 1B; Supplementary Methods).

At the top of this list is YeaG, which rises 16-fold over its pre-onset baseline and stays at least seven-fold above it for the remainder of the time course (Fig. 1B). Its root-mean-square deviation from the template is 0.49, against a proteome-wide distribution centered near 2.4 (Supplementary Fig. S1E); of the quantified proteins only GlnK, YhdZ and RaiA lie closer to the template. The ten closest candidates, out to a distance of 1.94, were carried forward (Fig. 1C). The canonical proteases and their AAA+ unfoldases are not induced with YeaG: ClpA rises 2.2-fold at 6.75 h and falls to 0.55 of its baseline by 24 h, and ClpP, ClpX, Lon, HslV, HslU and FtsH stay between 0.3 and 1.4 times their baseline from the arrest of growth on (Supplementary Table S1). YeaG’s rank depends little on the shape of the template: it is first among candidates under the ramp used here and under a step at 6.0 h, and second, behind HchA, under a step at 7.0 h.

To test the nominees we used a rapid assay of endogenous β-galactosidase induction (Fig. 2A). Cells that have exhausted limiting ammonium are induced with isopropyl β-D-thiogalactopyranoside (IPTG). Making the new protein depends in part on amino acids released by turnover of pre-existing protein, so a strain that cannot perform that turnover should induce poorly.

**Figure 2.**
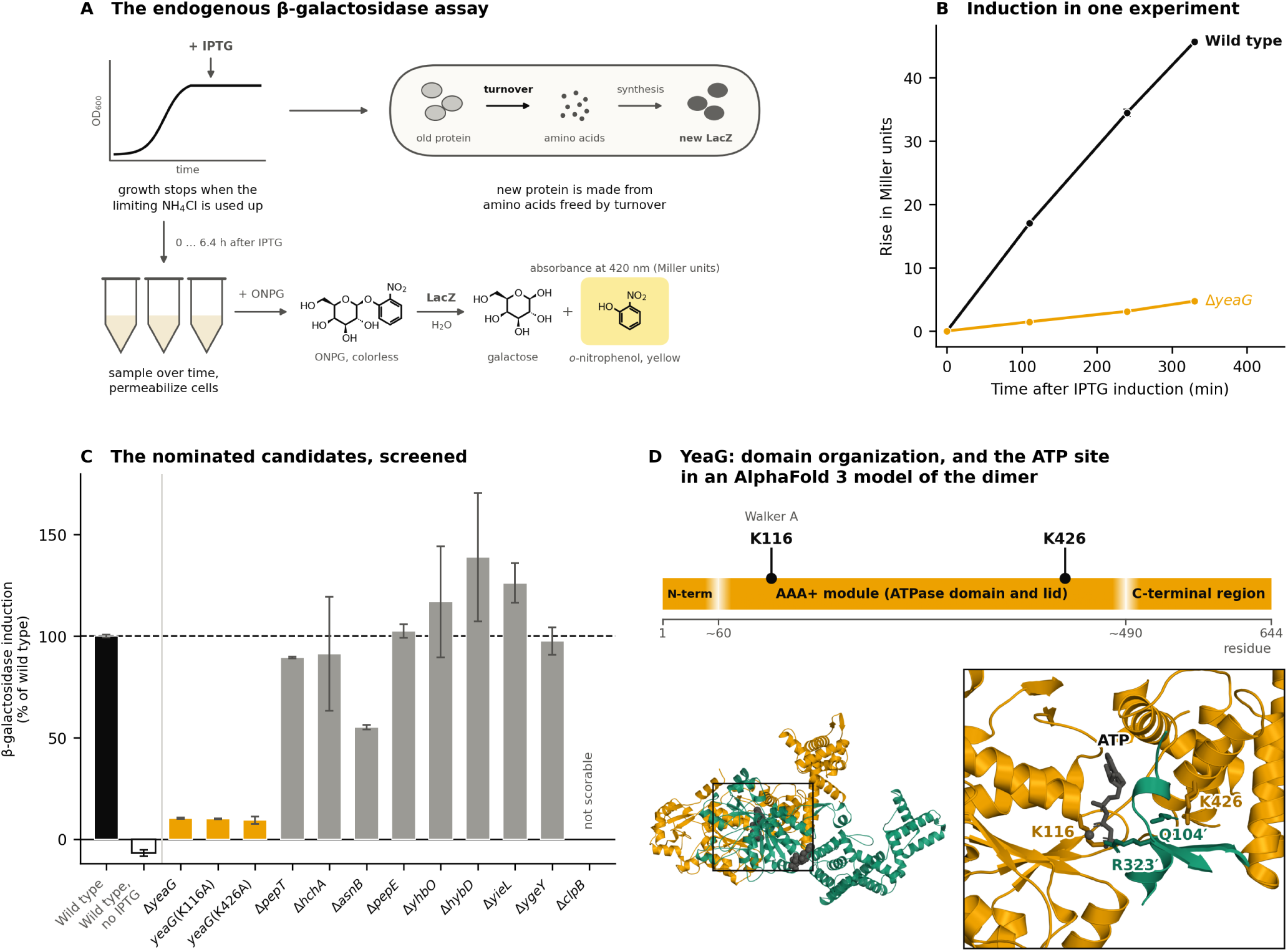
A β-galactosidase screen singles out YeaG and its ATP site. (**A**) The assay. Nitrogen-starved cells are induced with IPTG, and the synthesis of new β-galactosidase (LacZ) is read from the hydrolysis of *o*-nitrophenyl β-D-galactopyranoside (ONPG). (**B**) β-galactosidase activity of wild type and Δ*yeaG* after induction, as the rise over the value at induction, in one experiment; mean ± SD of three technical replicates. (**C**) β-galactosidase induction in deletions of the nominated candidates and in the two point mutants of *yeaG*, as a percentage of the wild type of the same experiment; mean ± SD of three replicates. Open bar, wild type without IPTG. Δ*clpB* grew too poorly to be scored. (**D**) Top, domain organization of YeaG with the two substituted lysines, K116 (Walker A) and K426 (proposed kinase domain). Bottom left, AlphaFold 3 model of the YeaG dimer with ATP; one protomer is gold, the second green, and the frame marks the region shown at right. Bottom right, the nucleotide site between the two protomers, with ATP·Mg (dark gray), K116 and K426 of the first protomer and R323′ and Q104′ of the second as sticks.

Wild-type cells induce β-galactosidase robustly under nitrogen starvation (Fig. 2B). Among the candidates that could be scored, only loss of YeaG strongly impairs induction (Fig. 2C). Δ*asnB* lowers it, but AsnB (asparagine synthetase B) is a biosynthetic enzyme whose loss may limit the synthesis of new protein directly, and we did not pursue it further. YeaG has been proposed to combine a AAA+ ATPase with a serine/threonine kinase (Fischer *et al*, 1996; Figueira *et al*, 2015), with K116 assigned to the Walker A motif of an N-terminal AAA+ domain (Pfam PF08298; Mistry *et al*, 2021) and K426, 310 residues away, to a C-terminal kinase domain (Figueira *et al*, 2015). To ask which of the two activities β-galactosidase induction requires, we repeated the assay with the chromosomal substitutions *yeaG*(K116A) and *yeaG*(K426A). Surprisingly, both reduce the response as severely as deleting the gene (Fig. 2C). An AlphaFold 3 model of the YeaG dimer with ATP suggests why: both lysines lie within the AAA+ module, which extends to about residue 490, at one nucleotide site formed between the two protomers (Fig. 2D; Abramson *et al*, 2024). K116, the Walker A lysine, contacts the bound ATP·Mg at 2.9 Å. The second protomer completes the site with its arginine finger R323, as in a canonical AAA+ ATPase. K426 lies in the lid, 10 Å from the nucleotide, and contacts Q104 of the second protomer, next to that arginine finger, in all ten models (2.5 to 3.2 Å). Both substitutions are therefore likely lesions of one ATP site, and whatever YeaG contributes to β-galactosidase induction is likely ATP-dependent.

### YeaG is required for cytoplasmic protein turnover, likely in an ATP-dependent manner

The evidence from the β-galactosidase assay is indirect, so we next measured protein turnover directly, by ^15^N labeling and mass spectrometry (Fig. 3A). Wild-type and mutant cells were grown to steady state in nitrogen-limited chemostats on ^14^N-ammonium and then switched to ^15^N-ammonium. Samples across the time course were quantified by TMTpro complement reporter ions (TMTproC; Johnson *et al*, 2021; Gupta *et al*, 2024), and apparent half-lives were fitted to the decay of the ^14^N pseudo-monoisotopic peak. At the chemostat’s 6 h doubling time a protein that is never degraded still halves every 6 h, which sets a ceiling on the apparent half-life; stabilization is seen as movement toward that ceiling.

**Figure 3.**
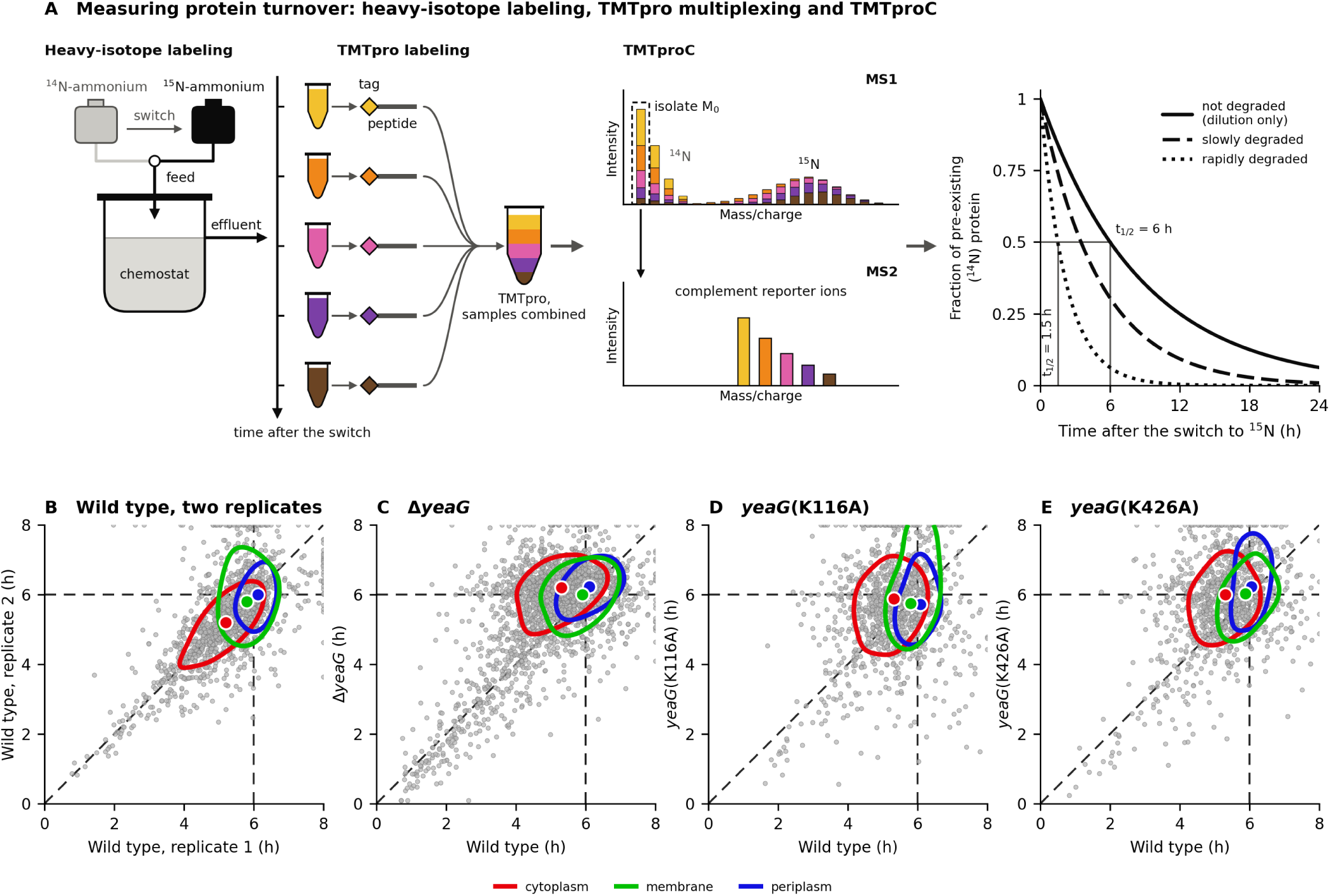
YeaG is required for cytoplasmic protein turnover, which is likely ATP-dependent. (**A**) Measurement of protein turnover (Gupta *et al*, 2024). Cells at steady state in nitrogen-limited chemostats are switched from ^14^N- to ^15^N-ammonium and sampled over time. The samples are labeled with TMTpro tags and combined, and the amount of pre-existing ^14^N peptide in each sample is read from the complement reporter ions of its pseudo-monoisotopic peak (TMTproC). Pre-existing protein declines by dilution, with a half-life of 6 h at this doubling time, and faster if it is also degraded. (**B**–**E**) Apparent protein half-lives in wild type (*x*) against the comparison strain (*y*); each marker is one protein. Diagonal, equality; dashed lines, the 6 h dilution limit. Contours enclose 50% of the probability mass of each compartment (cytoplasm red, membrane green, periplasm blue), and filled circles mark its density maximum. (**B**) Two wild-type biological replicates. (**C**) Δ*yeaG*. (**D**, **E**) *yeaG*(K116A) and *yeaG*(K426A).

Two wild-type biological replicates establish the reproducibility of the measurement (Fig. 3B; Supplementary Table S2). Against that baseline, deletion of *yeaG* stabilizes cytoplasmic protein broadly (Fig. 3C): the cytoplasmic population shifts off the diagonal toward longer half-lives, whereas membrane and periplasmic proteins move little.

Both point mutants reproduce the deletion phenotype: chromosomal *yeaG*(K116A) and *yeaG*(K426A) each stabilize cytoplasmic protein as loss of the gene does (Fig. 3D,E). Like β-galactosidase induction, cytoplasmic protein turnover requires YeaG and both lysines at its ATP site, and is therefore likely ATP-dependent.

### Co-evolution with YeaG nominates YcgB and YeaH

YeaG carries no recognizable peptidase domain. To ask what else belongs to the pathway without assuming what such a partner would look like, we turned to co-evolution: proteins that function together tend to be gained and lost together across genomes (Pellegrini *et al*, 1999), and their sequences tend to vary in a correlated way (Weigt *et al*, 2009; Ovchinnikov *et al*, 2014). We scored every *E. coli* protein with a usable alignment, 3,679 of them, against YeaG (Fig. 4A), using alignments built with AlphaFast (Perry *et al*, 2026).

**Figure 4.**
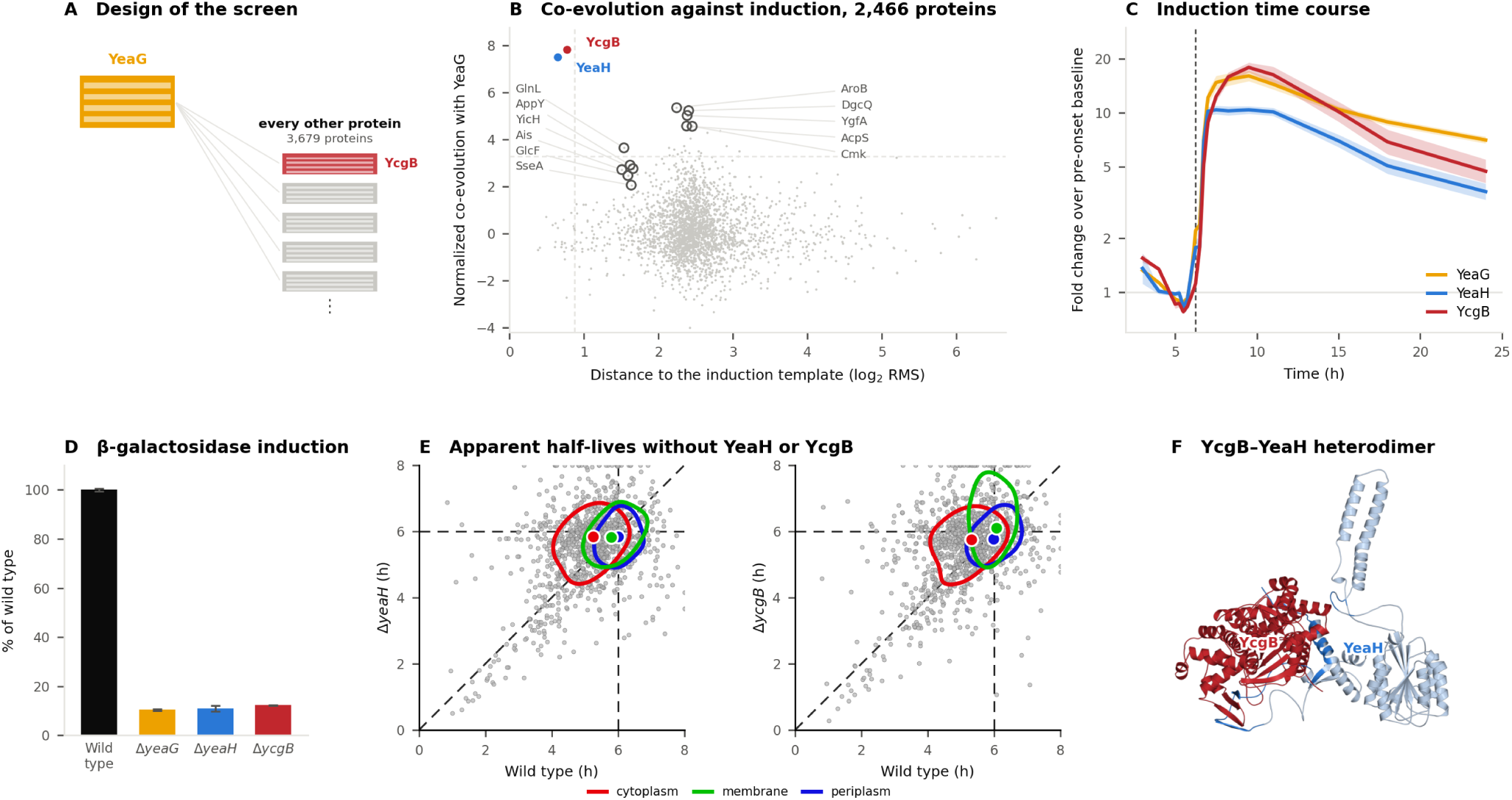
Co-evolution with YeaG nominates YcgB and YeaH. (**A**) Design. Each of 3,679 *E. coli* proteins is scored against YeaG. (**B**) Normalized co-evolution with YeaG against distance to the induction template (Supplementary Fig. S1E) for the 2,466 proteins with both measurements. Dashed lines, the 99th percentile of co-evolution and the 1st percentile of distance; open circles, the most extreme proteins on either axis. (**C**) YeaG, YeaH and YcgB across nitrogen starvation, as fold change over the pre-onset baseline; mean ± SEM of three replicates; dashed line, onset at 6.25 h. (**D**) β-galactosidase induction in the three deletions; mean ± SD of three technical replicates. (**E**) Apparent protein half-lives in wild type against Δ*yeaH* and against Δ*ycgB*, drawn as in Fig. 3. (**F**) AlphaFold 3 model of the YcgB–YeaH heterodimer. YeaH is drawn solid where the AlphaFold 3 and Boltz-2 models agree, at its contact with YcgB, and pale elsewhere.

The statistic counts correlated substitution between species-paired alignments, in which the same organism occupies the same row in both proteins (Supplementary Fig. S2A). For YeaG and YcgB, the strongest inter-protein column pair couples YeaG position 317 to YcgB position 73: asparagine with serine in 87% of the scored species and methionine with arginine in 8%, where independence between the two columns would predict the latter combination in 0.8%.

YcgB and YeaH are the two highest-scoring proteins in the *E. coli* proteome (Fig. 4B; Supplementary Fig. S2B,C; Supplementary Table S3). This ranking is reciprocal: anchoring the same screen on YeaH returns YeaG first and YcgB second on the anchor-corrected score, and anchoring on YcgB returns YeaG first. *yeaH* shares an operon with *yeaG*, and its deletion shortens the lag on recovery from nitrogen starvation as that of *yeaG* does (Figueira *et al*, 2015).

Both partners are inherited with YeaG. The families of YeaH and YcgB are each present in 99.1% of the 5,137 organisms that carry the YeaG family, against 5% for an unrelated family, and *yeaH* and *ycgB* lie within ten genes of *yeaG* in 91% and 66% of 4,327 genomes carrying one copy of each (about 0.5% by chance). In *E. coli*, *ycgB* sits at a separate locus from the *yeaGH* operon and still ranks first. No annotated peptidase scores high: of the 58 proteins with a characterized MEROPS entry, none reaches the 99th percentile of co-evolution with YeaG, and as a set they are indistinguishable from the proteome in induction kinetics; the canonical proteases and their unfoldases rank no higher than 95th of 3,679 proteins (HslU 95th, HslV 222nd, Lon 454th, FtsH 1,500th, ClpA 1,508th, ClpX 2,160th, ClpP 2,665th).

Co-evolution and co-induction are independent measurements, and YcgB and YeaH are extreme on both (Fig. 4B). For the 2,466 proteins carrying both, the two axes are uncorrelated across the proteome (ρ = −0.045). All three proteins are induced together on the same schedule (Fig. 4C).

Deleting either partner reproduces the phenotypes of Δ*yeaG*. In the β-galactosidase assay, Δ*yeaG*, Δ*yeaH* and Δ*ycgB* are indistinguishable from one another (Fig. 4D). In the chemostat, deleting either gene stabilizes cytoplasmic proteins as deleting *yeaG* does (Fig. 4E; Δ*yeaG* in Fig. 3C). The partners are not required merely to maintain YeaG: in a label-free proteome of the same strains at one time point of nitrogen starvation, YeaG is 1.4-fold wild type in Δ*yeaH* and 1.7-fold in Δ*ycgB*. The two partners do depend on each other: YeaH falls to 0.41-fold without YcgB and YcgB to 0.59-fold without YeaH (Welch p = 0.007 and 0.045), more than either falls without YeaG (0.74- and 0.66-fold; Supplementary Fig. S2D).

Structure prediction places YcgB and YeaH in direct contact as a 1:1 heterodimer, with an AlphaFold 3 interface predicted TM-score (ipTM) of 0.80 (Fig. 4F; Abramson *et al*, 2024). The smallest predicted aligned error between the two chains is 1.08 Å. An independent predictor, Boltz-2, places the contact in the same way: with the two predictions aligned on YcgB, YeaH’s interface residues lie a median 1.0 Å apart, while its other residues differ by a median 10.0 Å.

### The YeaG pathway and the canonical proteases are two degradation pathways with largely distinct substrates

To compare what the YeaG pathway degrades with what the canonical proteases degrade, we set the present chemostat data beside our earlier measurements on Δ*clpP* Δ*lon* Δ*hslV* and defined the substrates of both by the criteria published with that survey (Gupta *et al*, 2024): a protein is a substrate of a pathway if it is confidently degrading in wild type, is confidently stabilized in the knockout (Δ*yeaG*, Δ*yeaH* and Δ*ycgB* taken together for the YeaG pathway), and loses at least 60% of its active degradation there (Methods; Supplementary Table S4). Judged by the rate at which periplasmic and exported proteins, which cannot be substrates of a cytoplasmic pathway, pass these criteria, the false-discovery rate is 13% for the YeaG pathway and 8% for the canonical proteases.

The effect of deleting *yeaG* on protein half-lives is largely confined to the cytoplasm (Fig. 5A). With proteins assigned to compartments from their UniProt annotation (Supplementary Methods), the median apparent half-life of cytoplasmic proteins rises from 5.1 h in wild type to 6.1 h in Δ*yeaG*, a median gain per protein of 0.74 h, and the fraction above 5.5 h rises from 30% to 75%.

**Figure 5.**
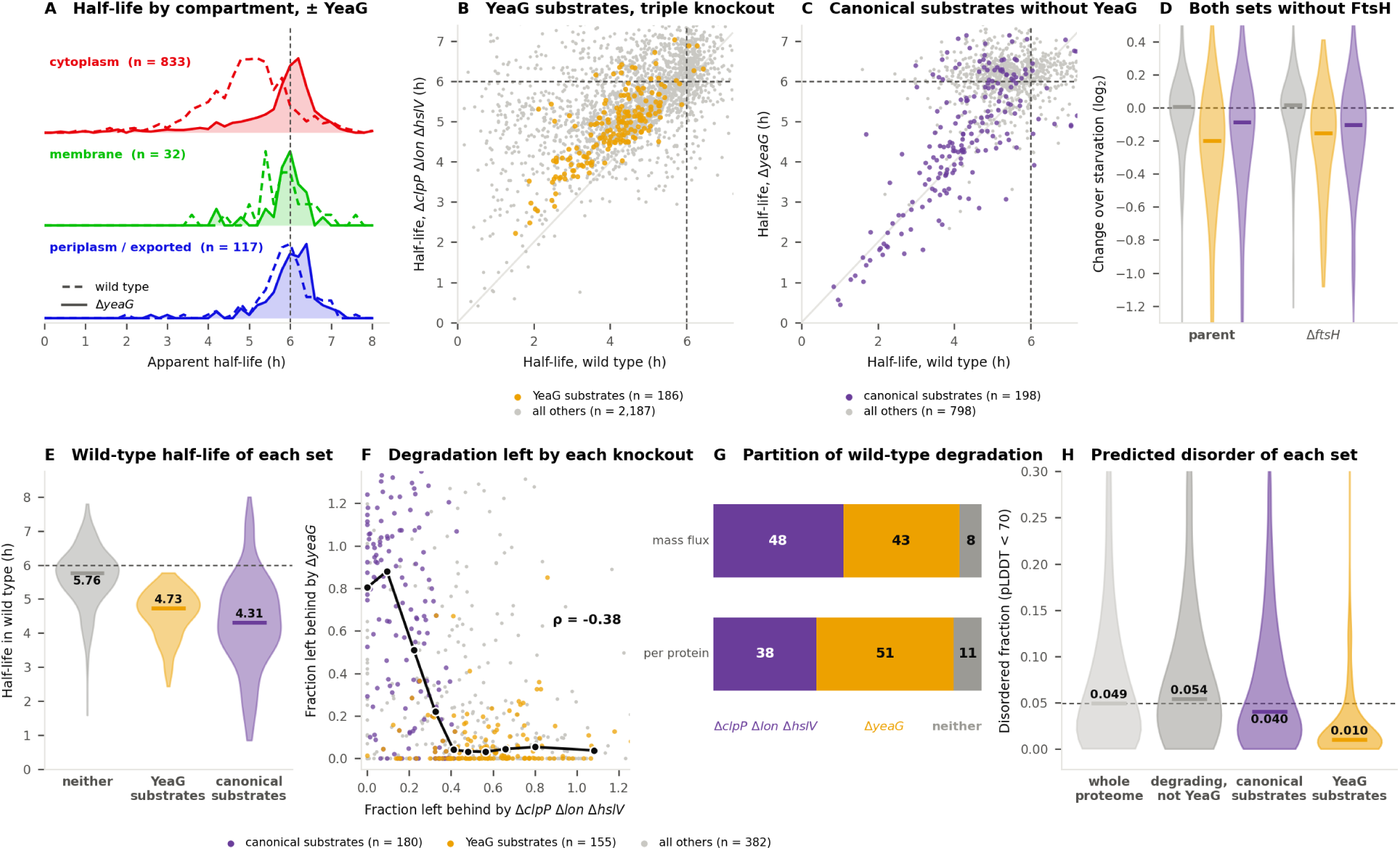
The YeaG pathway and the canonical proteases are two degradation pathways with largely distinct substrates. YeaG-pathway substrates are gold, substrates of the canonical proteases purple and all other proteins gray. (**A**) Distribution of apparent half-lives by subcellular compartment in wild type (dashed) and Δ*yeaG* (solid), each curve scaled to equal height. Dashed lines at 6 h in (A–C, E) mark the dilution limit. (**B**) Apparent half-life in Δ*clpP* Δ*lon* Δ*hslV* against wild type (data of Gupta *et al*, 2024). YeaG-pathway substrates are mostly unaffected by Δ*clpP* Δ*lon* Δ*hslV*. (**C**) Apparent half-life in Δ*yeaG* against wild type. Canonical-protease substrates are mostly unaffected by Δ*yeaG*. (**D**) Change in protein abundance over nitrogen starvation in batch culture, in the parent strain and in Δ*ftsH* (data of Gupta *et al*, 2024), relative to cytoplasmic proteins in neither set; bar, median. (**E**) Violin plot of apparent half-life in wild type for each set; bar and number, median. (**F**) Fraction of each protein’s wild-type degradation left by Δ*clpP* Δ*lon* Δ*hslV* (*x*) and by Δ*yeaG* (*y*). Black line, running median; ρ, Spearman correlation. (**G**) Partition of the wild-type degradation of the proteins in (F) with a known concentration, in percent, between Δ*clpP* Δ*lon* Δ*hslV* (purple), Δ*yeaG* (gold) and neither (gray); upper bar, weighted by mass flux; lower bar, per protein. (**H**) Predicted disorder, the fraction of residues with AlphaFold predicted local distance difference test (pLDDT) < 70; dashed line, the proteome median.

Each pathway’s substrates were then plotted on the other pathway’s experiment. YeaG-pathway substrates, drawn on the wild-type versus Δ*clpP* Δ*lon* Δ*hslV* comparison, keep much of their degradation (Fig. 5B). Canonical substrates, drawn on our wild-type versus Δ*yeaG* comparison, likewise sit near the diagonal (Fig. 5C). Both sets also fall when FtsH, the fourth ATP-dependent protease, is absent: in nitrogen-starved batch cultures (Gupta *et al*, 2024), YeaG-pathway and canonical substrates decline relative to other cytoplasmic proteins in Δ*ftsH* about as much as in its parent strain (Fig. 5D).

The two substrate classes differ in how fast they turn over (Fig. 5E). In our wild type, canonical substrates are the faster class, with a median apparent half-life of 4.3 h against 4.7 h for YeaG-pathway substrates, and both are well separated from the 5.8 h of proteins assigned to neither.

The central comparison asks, for each protein, how much of its wild-type degradation each knockout removes (Fig. 5F). The two are anti-correlated (Spearman ρ = −0.38, p = 2×10⁻^25^): what the canonical proteases fail to degrade is what requires YeaG. The relationship is not a gradient but a division of substrates. Where the canonical triple removes nearly all of a protein’s degradation, deleting *yeaG* leaves ∼84% of it untouched; by the point at which the triple removes about two-thirds, Δ*yeaG* leaves ∼22%; and across every protein the canonical proteases leave substantially undegraded, Δ*yeaG* removes nearly everything, with median survival of ∼4%. The anti-correlation is not an artifact of turnover rate: the partial rank correlation controlling for both wild-type rates is −0.36.

To partition the total degradation between the two routes (Fig. 5G), each protein’s wild-type active degradation is divided into the part the canonical triple removes, the part Δ*yeaG* removes, and what neither removes; degradation that both remove is split equally between the two. Over the 690 proteins with measurable wild-type degradation in both datasets and a known concentration, weighted by mass flux, the division is 48% canonical, 43% YeaG pathway and 8% neither. Counting each protein once, it is 38%, 51% and 11%. The two weightings differ more sharply in the simplest summary: for the median protein, Δ*yeaG* leaves 11% of wild-type degradation and the canonical triple 44%, whereas by mass flux over all quantified proteins, the measure of the earlier survey, Δ*yeaG* leaves 72% and the triple 40%. The YeaG pathway removes most of the degradation of most proteins, while flux is carried disproportionately by the fast, abundant proteins the canonical proteases take.

The YeaG–YeaH–YcgB pathway’s substrates have a consistent character. They are better folded than the substrates of the canonical proteases: a median disordered fraction of 0.010 against 0.040, a four-fold difference (p = 4×10⁻^18^; Fig. 5H). By functional annotation, the pathway acts most strongly on metabolic enzymes: aminoacyl-tRNA synthetases are the most strongly affected class, followed by peptidoglycan synthesis, carbohydrate metabolism, ligases, pyridoxal-phosphate enzymes and lyases (Supplementary Fig. S3A). Not among its substrates in the chemostat are the ribosome, membrane and transport proteins, iron and iron–sulfur proteins, and the DNA-binding and transcriptional regulators. Ribosomal proteins are hardly degraded there in wild type, with a median half-life of 5.9 h against the 6 h dilution limit, although they fall in batch starvation (Supplementary Fig. S1).

The YeaG pathway does not require ClpP, Lon or HslV. In both triple-knockout runs of the earlier survey, YeaG-pathway substrates keep about as much of their degradation as proteins assigned to neither pathway (median 0.81 and 0.49 of the wild-type rate), whereas canonical substrates fall to 0.25 and 0.13 (Supplementary Fig. S3B). Conversely, the proteins classified in that survey as still actively degrading in the triple knockout (Gupta *et al*, 2024) lose a median 0.95 of their active degradation in Δ*yeaG*, against 0.56 for the redundant class and none for the additive, ClpP-only and Lon-only classes (Supplementary Fig. S3C).

### Raising or removing the YeaG–YeaH–YcgB module moves its substrates in independent data

A substrate definition derived from loss of the pathway should also predict what happens when the pathway is raised, and a published dataset allows that test. SdsR is an RpoS-dependent small RNA that base-pairs with the 5′ untranslated region of *yeaG* and represses its translation; in cells lacking it, YeaG and YeaH are about two-fold more abundant after 24 h of nitrogen starvation while the *yeaGH* mRNA is unchanged (McQuail *et al*, 2024; Fig. 6A). The interaction data of that study also contain SdsR paired with the 5′ untranslated region of *ycgB*, so the small RNA may act on both loci of the module. We scored the deposited proteome of that experiment, from a different strain, medium and laboratory, against the substrate classes of Fig. 5. In Δ*sdsR* all three module proteins rise and the YeaG-pathway substrates fall by a median of 0.31 log₂ units (p = 9×10⁻^29^), while the canonical-protease substrates do not move (Fig. 6B). The more Δ*yeaG* lengthens a protein’s half-life in our chemostats, the more that protein falls in Δ*sdsR* (Spearman ρ = −0.39; Fig. 6C). The fall is post-transcriptional and is not seen in the other mutants of the same experiment (Supplementary Fig. S4). Raising the module thus lowers the proteins that its loss stabilizes, which is orthogonal gain-of-function support for the substrate assignment.

**Figure 6.**
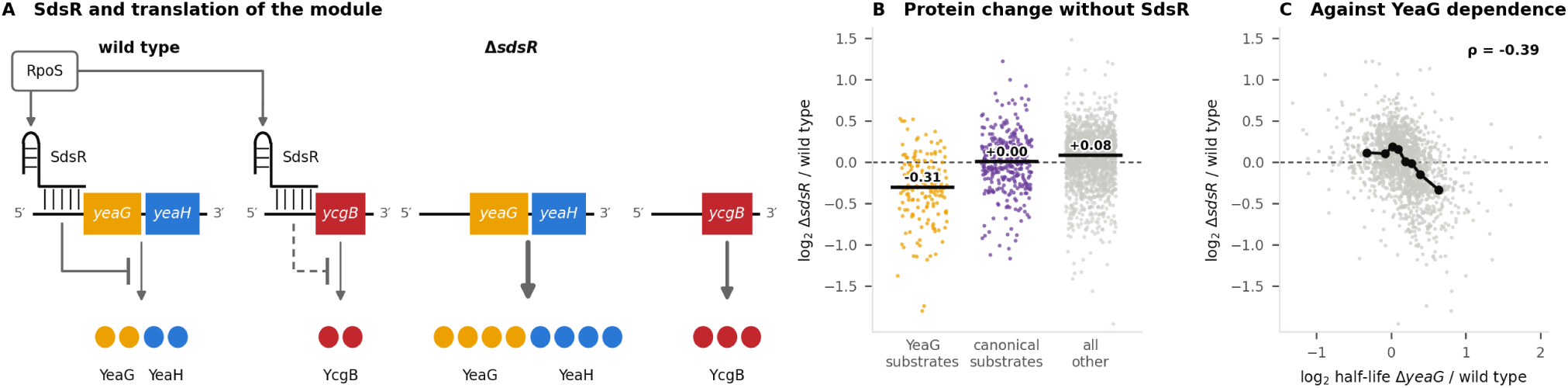
Raising the module lowers its substrates. (**A**) SdsR, an RpoS-dependent small RNA, base-pairs with the 5′ untranslated regions of *yeaGH* and *ycgB*; it represses translation of *yeaG* (McQuail *et al*, 2024), and repression of *ycgB* (dashed) is inferred. (**B**) Protein change in Δ*sdsR* relative to wild type after 24 h of nitrogen starvation (data of McQuail *et al*, 2024) for YeaG-pathway substrates (gold), canonical-protease substrates (purple) and all other quantified proteins (gray); median (bar). (**C**) The same change against each protein’s dependence on YeaG, the log₂ ratio of its half-life in Δ*yeaG* to that in wild type; black, medians of bins; ρ, Spearman correlation.

Loss of the module can also be tested in data that had no part in defining the sets. We measured wild type, Δ*yeaG*, Δ*yeaH*, Δ*ycgB*, *yeaG*(K116A) and *yeaG*(K426A) label-free at one time point of nitrogen starvation, three cultures per strain, and scored each run by the median abundance of the 182 YeaG-pathway substrates quantified, relative to wild type and to the whole proteome (Supplementary Fig. S5). In all five mutants the substrates are higher than in wild type. The shifts are small, 4 to 8%, but all fifteen mutant runs lie above all three wild-type runs (p = 0.001). Non-substrate sets matched on abundance or half-life and the canonical-protease substrates do not rise.

### The cell holds about one YeaH and half a YcgB per six YeaG, and YcgB carries a conserved predicted metal site

AAA+ ATPases work as rings (Erzberger & Berger, 2006), and the one determined structure in the YeaG family, TpkB of *Thermus thermophilus*, is a hexamer (Torii *et al*, 2026). To ask how many copies of YeaH and YcgB the cell holds for such a ring, we analyzed 34 samples of one culture of the time course, taken between 3 and 51 h, and estimated the abundance of the three proteins, as fractions of all protein molecules, with CALIPER (Fig. 7A; Pujari *et al*, 2026). From the arrest of growth onward the cell holds 0.9 copies of YeaH (95% credible interval 0.3 to 2.4) and 0.5 copies of YcgB (0.2 to 1.4) per six YeaG, and neither point estimate reaches two copies at any time.

**Figure 7.**
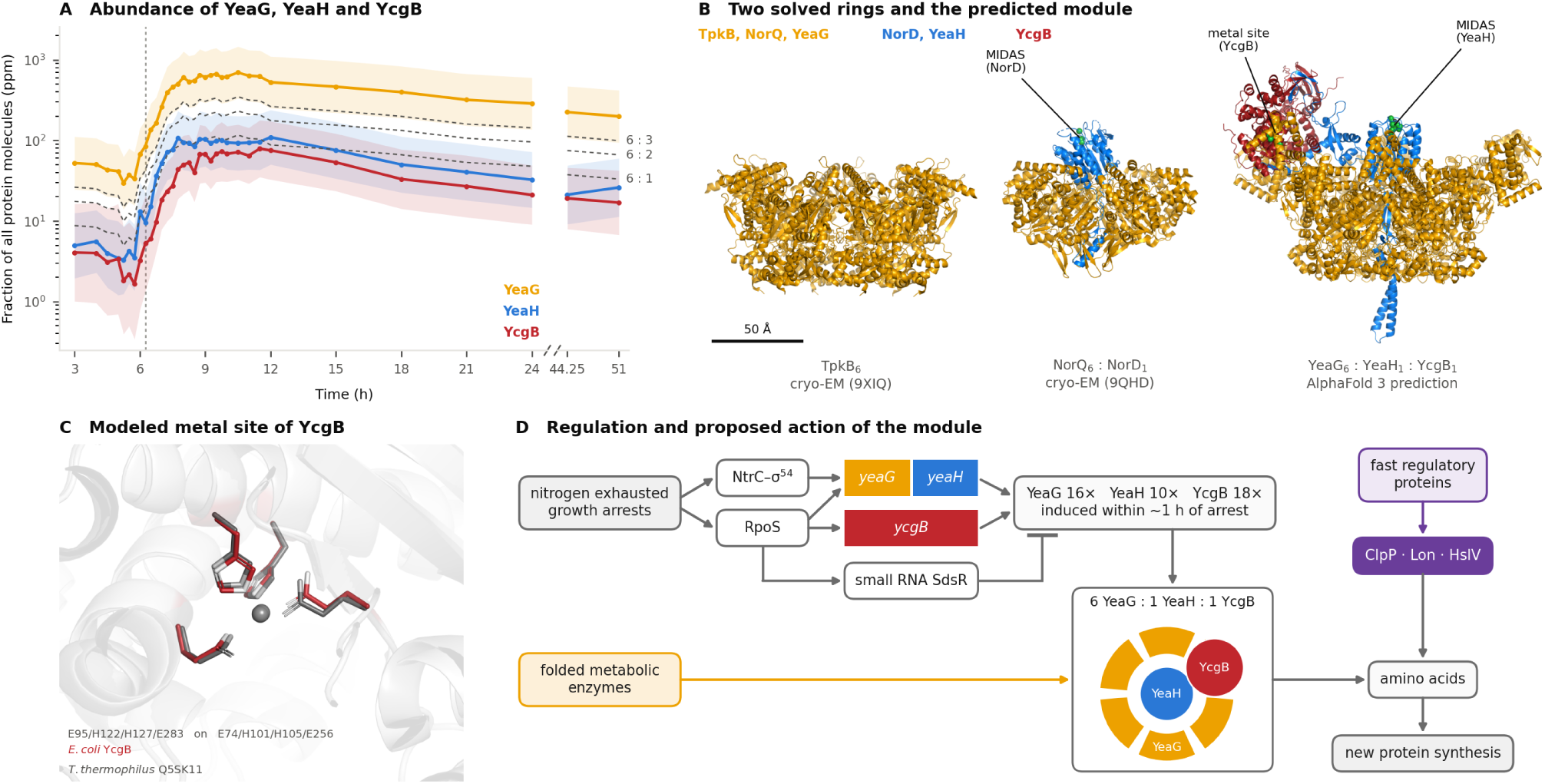
A proposed model for the YeaG–YeaH–YcgB pathway. (**A**) Abundance of YeaG, YeaH and YcgB across nitrogen starvation, as the fraction of all protein molecules (CALIPER; Pujari *et al*, 2026). Points, posterior medians; bands, 95% credible intervals; dashed vertical, growth arrest at 6.25 h; dashed curves mark one, two and three copies per six YeaG. (**B**) Two experimentally determined structures of related proteins beside the predicted module. Left, the hexamer of TpkB, the YeaG-family protein of *Thermus thermophilus* (Torii *et al*, 2026). Middle, NorQ₆:NorD₁ (Kahle *et al*, 2026), in which NorQ is the AAA+ ring and NorD the vWA partner. Right, the predicted YeaG₆:YeaH₁:YcgB₁. Green spheres, the MIDAS residues of YeaH and of NorD and the metal-site residues of YcgB. (**C**) The modeled metal site of *E. coli* YcgB superimposed on that of the *T. thermophilus* homolog Q5SK11 (dark gray). (**D**) Regulation and proposed action. NtrC–σ^54^ drives the *yeaGH* operon, both *yeaGH* and *ycgB* depend on RpoS (Weber *et al*, 2005), and the RpoS-dependent small RNA SdsR represses translation of *yeaG* and likely also *ycgB* (McQuail *et al*, 2024). In the proposed action, a ring of six YeaG with one YeaH and one YcgB unfolds substrates, including well-folded enzymes, and YcgB, the candidate peptidase, cleaves them; degradation by this pathway is comparatively slow. The canonical ATP-dependent proteases degrade a faster and largely distinct set of proteins. Amino acids released by both return to protein synthesis and other cellular functions.

One partner per ring is the architecture of two characterized complexes of a MoxR-type AAA+ ATPase with a von Willebrand factor A (vWA) partner: NorQ₆:NorD₁ of *Paracoccus denitrificans*, which inserts the non-heme iron into nitric oxide reductase (Fig. 7B; Kahle *et al*, 2023, 2026), and the Rubisco activase CbbQ₆:CbbO₁ of *Acidithiobacillus ferrooxidans* (Tsai *et al*, 2015). Both are distinct from the module: NorQ and CbbQ belong to a different AAA+ family than YeaG, and NorD and CbbO are vWA proteins other than YeaH, so they are precedents for the architecture and play no part in the co-evolution and co-inheritance. YeaH is predicted to be a vWA protein (Mistry *et al*, 2021). AlphaFold 3, supplied with six YeaG, one YeaH and one YcgB, places YeaH on the axis of the YeaG ring (Fig. 7B). So far we have not detected such an assembly. In native lysate of nitrogen-starved cells separated by size exclusion, YeaG elutes at an apparent 95 kDa without added nucleotide and at 75 kDa with ATPγS, against a monomer mass of 74.5 kDa, while HslU moves from 69 kDa to 289 kDa, its hexamer, with ATPγS (Supplementary Fig. S6). YeaH and YcgB, which are predicted to bind each other, do not co-elute either.

The residues of the metal-ion-dependent adhesion site (MIDAS) of YeaH, D256, S258, S260 and T315, are among its ten most conserved positions, and in the predicted assembly the site is covered by neither YeaG nor YcgB and lies on the axis of the ring (Fig. 7B). In integrin vWA domains the cation of this site is completed by an acidic side chain of the bound ligand (Lee *et al*, 1995; Emsley *et al*, 2000), and NorD and CbbO need their MIDAS, and acidic surface residues of the target, to act on nitric oxide reductase and on Rubisco (Tsai *et al*, 2015; Kahle *et al*, 2023), so we asked whether structure prediction places substrates there. When YeaH was co-folded with 446 *E. coli* proteins, an aspartate or glutamate of the partner was placed on the MIDAS ion for 19 of 148 YeaG-pathway substrates (13%) and for 24 of 298 other proteins (8%); the enrichment is modest and not significant (p = 0.13), although three of the ten fastest-degrading substrates are among them.

YcgB carries a predicted metal site (Fig. 7C; Supplementary Fig. S7). H122, H127 and E283 coordinate a modeled metal ion in three prediction architectures, and E95, the fourth residue of the site, does so in most models (10 of 15, 3 of 5 and 5 of 5); each of the four is identical in 99.8% of the aligned sequences, and the site of the *T. thermophilus* homolog superimposes on it to 0.24 Å. YcgB belongs to the SpoVR family, which Pfam places in the clan of the zinc-dependent metallopeptidases (Mistry *et al*, 2021). However, the site is not that of a canonical zincin, since the glutamate of the HExxH motif is missing.

## Discussion

YeaG is required for cytoplasmic protein turnover during nitrogen starvation, acts with YeaH and YcgB, and degrades a population of proteins largely distinct from those the canonical proteases take. The pathway has a function that the β-galactosidase assay measures directly: a cell without an external nitrogen source can make a new protein only from the amino acids of existing ones, and without YeaG, YeaH or YcgB nitrogen-starved cells are severely inhibited in their ability to make new β-galactosidase (Fig. 4D).

The proteins that lose their degradation in Δ*yeaG* are largely not those that lose it in Δ*clpP* Δ*lon* Δ*hslV* (Fig. 5F). Canonical substrates turn over faster and include the short-lived regulatory proteins those proteases are known for (MacKrell *et al*, 2026); YeaG-pathway substrates are slower, better folded, and dominated by metabolic enzymes, with aminoacyl-tRNA synthetases the most strongly affected class. They include MetB, MetE and the S-adenosylmethionine synthetase MetK, which may contribute to the rise of methionine and S-adenosylmethionine reported for Δ*yeaG* cells after 24 h of nitrogen starvation (Switzer *et al*, 2018b).

Three proteins form the module: YeaH and YcgB are the two highest-scoring proteins in the proteome by co-evolution with YeaG and are co-induced upon nitrogen starvation (Fig. 4B,C; Supplementary Fig. S2B,C), and deleting either reproduces the Δ*yeaG* phenotypes (Fig. 4D,E). The same three proteins have been identified under carbon starvation from gene neighborhood and a structure-prediction screen, and named SpdA, SpdB and SpdC (Okano *et al*, 2026). The three families occur together in 5,058 organisms of 1,042 genera, in twelve bacterial phyla and in the haloarchaea. YeaH contacts YcgB: structure prediction places the two in a 1:1 heterodimer (Fig. 4F), and the recombinant proteins have been purified as a 1:1 complex (Okano *et al*, 2026). In our native lysate the two do not co-elute (Supplementary Fig. S6).

YeaG is likely a AAA+ ATPase, not a kinase. It is annotated as a serine/threonine kinase (Fischer *et al*, 1996; Figueira *et al*, 2015), and the two substitutions used here have been interpreted as separately disabling an ATPase and a kinase activity (Figueira *et al*, 2015), although structure prediction places both at one nucleotide-binding site (Fig. 2D). Purified YeaG was reported to phosphorylate itself and casein (Tagourti *et al*, 2008), but the activity could not be reproduced (Switzer, 2019). Neither the biochemistry of the family (Zhang *et al*, 2022; Sangwan *et al*, 2026; Torii *et al*, 2026; Okano *et al*, 2026) nor our genetics, in which both substitutions give the phenotype of the deletion, supports the kinase reading.

A ring of six YeaG is inferred, not observed. The cell holds ∼0.9 copies of YeaH and ∼0.5 copies of YcgB per six YeaG (Fig. 7A), which is what a ring of six YeaG carrying at most one copy of each partner predicts, as in the two characterized complexes of a MoxR ATPase with a vWA partner, NorQ₆:NorD₁ (Fig. 7B; Kahle *et al*, 2023, 2026) and CbbQ₆:CbbO₁ (Tsai *et al*, 2015). The ring itself we did not detect: in native lysate YeaG runs at the size of a monomer or dimer, with or without ATPγS (Supplementary Fig. S6). Purified wild-type YeaG is likewise monomeric, and a Walker B variant, E263Q, forms a hexamer with ATP (Okano *et al*, 2026). Assembly may therefore be transient, or depend on a signal of the starved state.

In the predicted assembly the MIDAS of YeaH lies uncovered on the axis of the ring (Fig. 7B), and a YeaH variant with D256, S258 and S260 replaced by alanine has been reported not to restore degradation under carbon starvation (Okano *et al*, 2026). Integrin vWA domains hold their ligands through this site, so it is attractive to speculate that YeaH holds substrates there. Our co-folding screen gave no significant support for this.

The peptidase is not identified. YeaG carries no recognizable peptidase domain. The slow, ATP-dependent hydrolysis of casein reported for the *Bacillus subtilis* homolog PrkA (Zhang *et al*, 2022) was not found with purified *B. anthracis* PrkA (Sangwan *et al*, 2026), so something else is likely to cleave the peptide bonds. In every characterized ATP-dependent protease the unfoldase is physically joined to its peptidase, and the unfolded chain passes directly into the proteolytic chamber (Sauer & Baker, 2011). The coupling has a reason: a polypeptide released into the cytoplasm after unfolding could refold, and the substrates of this pathway are among the best-folded proteins in the proteome (Fig. 5H). We therefore expect the peptidase to be held at YeaG, and YcgB is the top candidate. It is required for the same degradation, ranks first in the proteome by co-evolution with YeaG, binds YeaH, and carries a conserved predicted metal site (Fig. 7C; Supplementary Fig. S7). YcgB belongs to the SpoVR family, which Pfam places in the clan of the zinc-dependent metallopeptidases (Mistry *et al*, 2021), although the site is not that of a canonical zincin. A YcgB variant with alanine substitutions at the site does not restore bulk degradation under carbon starvation (Okano *et al*, 2026). No proteolytic activity has been demonstrated for YcgB or for any SpoVR protein, and other (non-ATP-dependent) peptidases of the cell could cleave what YeaG unfolds, instead of YcgB or together with it.

The *yeaGH* operon is an NtrC–σ^54^ target (Zimmer *et al*, 2000), and *yeaGH* and *ycgB* both depend on RpoS for their expression (Weber *et al*, 2005), so two starvation programs converge on one pathway (Fig. 7D). The RpoS-dependent small RNA SdsR represses translation of *yeaG* and also pairs with the leader of *ycgB* (McQuail *et al*, 2024). In the deposited proteome of that study all three module proteins are higher in Δ*sdsR*, 1.6- to 2.1-fold at 24 h, and the substrates defined here are lower, in proportion to each protein’s dependence on the pathway (Fig. 6). The level of the module therefore limits the rate of degradation in the starved cell.

In the model, YeaG engages folded, slow-turning metabolic enzymes and unfolds them, a peptidase held at the ring through YeaH, with YcgB as the candidate, cleaves the unfolded chain, and the amino acids released return to protein synthesis (Fig. 7D). The alternative reading is that YeaG does no mechanical work on any substrate. The MoxR proteins that the YeaG family most resembles are activases rather than unfoldases: they remodel or mature one particular partner, often by inserting a cofactor (Snider & Houry, 2006; Tsai *et al*, 2020; Kahle *et al*, 2023). On that reading YeaG and YeaH would activate YcgB, and the proteolysis we measure would be the work of YcgB alone. Every genetic result in this paper is compatible with it, because all three genes are required either way. What argues against it is the substrate class: a single matured peptidase would have to acquire selectivity for hundreds of proteins that the canonical machinery does not take, and without an unfoldase it would not be expected to digest the most folded proteins in the proteome.

YeaG is also required for starvation-induced proteolysis under carbon starvation (Manzanarez *et al*, 2026), and a recent preprint reports that YeaH and YcgB are required with it (Okano *et al*, 2026). In the published proteomes of the carbon run-out (Manzanarez *et al*, 2026), the YeaG-pathway substrates defined here under nitrogen limitation are the proteins that the *yeaG* deletion retains: their change in abundance between 1.5 and 24 h after glucose exhaustion is higher in Δ*yeaG* than in wild type by a median 0.34 log₂ units, against −0.01 for proteins assigned to neither pathway (p = 5×10⁻^20^). In our label-free knockout set the score of the substrates exceeds wild type in Δ*yeaG* by 0.091 log₂ units under carbon starvation (p = 0.028) and by 0.089 under nitrogen starvation. Regulation differs: under nitrogen starvation NtrC drives *yeaGH* directly and the module is induced within an hour of growth arrest (Fig. 4C), whereas under carbon starvation its expression depends on RpoS and the protein accumulates over hours (Manzanarez *et al*, 2026). And for carbon and phosphate, limited growth is not starvation: in carbon- or phosphate-limited chemostats, where cells keep growing, the YeaG-pathway substrates are as stable as other proteins (median apparent half-life 5.6 h and 5.7 h at a 6 h doubling time, against 5.7 h and 5.6 h), whereas under nitrogen limitation they are degraded (4.3 h against 5.1 h; data of Gupta *et al*, 2024).

The two studies of the module differ in where they place the final proteolysis. Okano *et al* (2026) measure the release of label from pre-labeled bulk protein during the first six hours of carbon starvation, in protease deletions with and without *yeaG*, and propose that the module perturbs and partially cleaves its substrates, which ClpAP, ClpXP and Lon then degrade. We follow individual proteins under nitrogen limitation, and our data do not fit an obligatory hand-off. In a strain lacking ClpP, Lon and HslV the degradation of YeaG-pathway substrates does not collapse: their median active degradation rate is 0.81 of wild type in one run and 0.49 in the other, close to the 0.79 and 0.58 of proteins assigned to neither pathway (Supplementary Fig. S3B). Conversely, the proteins classified earlier as still actively degrading in that strain (Gupta *et al*, 2024) lose a median 0.95 of their active degradation in Δ*yeaG* (Supplementary Fig. S3C). The bulk measurements under carbon starvation point the same way: Δ*clpP* cells are reported to degrade about 12% of pre-labeled protein in six hours and a strain lacking ClpP, ClpX and Lon slightly more, which falls to about 4% once *yeaG* is deleted as well (Okano *et al*, 2026). A hand-off remains possible for the minority of proteins that lose most of their degradation to either perturbation.

Several results here are indirect. We have not measured ATP hydrolysis by YeaG and have not shown that it binds or unfolds any substrate, and the evidence that it acts on proteins directly is genetic and structural, not biochemical. An assay of proteolysis by the assembled module is not yet within reach, because the assembly has not been isolated: wild-type YeaG is a monomer when purified, and the pair of YeaH and YcgB does not retain YeaG even as the ATP-bound E263Q hexamer (Okano *et al*, 2026). Every structural statement about the three proteins is an argument from sequence and from predicted structures rather than a measurement of function. FtsH is not required for the decline of either substrate set in batch starvation (Fig. 5D), but a partial contribution remains unexcluded, since the Δ*ftsH* strain does not survive a chemostat and no per-protein turnover data exist for it.

Outside the laboratory few microbes grow exponentially for long; much of their existence is spent starved of one nutrient or another. Pathways that sustain cells through starvation are therefore central to microbial life. For the YeaG–YeaH–YcgB pathway much remains to be discovered: how the module assembles, how it is activated and selects its substrates, which peptidase completes the degradation, and whether it also operates under starvation for other nutrients.

## Materials and Methods

### Detailed protocols and analysis procedures are given in the Supplementary Methods

#### Strains and growth

All experiments used *Escherichia coli* NCM3722 and derivatives. Δ*yeaG* was made by P1 transduction from the Keio collection (Baba *et al*, 2006), the other single-gene deletions by lambda Red recombineering (Datsenko & Wanner, 2000), and the chromosomal point mutants *yeaG*(K116A) and *yeaG*(K426A) by scarless Cas9-assisted recombineering (Reisch & Prather, 2015). The Δ*clpP* Δ*lon* Δ*hslV* strain, on which the classification of canonical-protease substrates relies, was constructed in this laboratory, entirely in the NCM3722 background. Our earlier paper (Gupta *et al*, 2024) erroneously states that the strain was provided by another laboratory: the transfer was delayed, and we had constructed the strain ourselves before it arrived. We confirmed the Δ*clpP* Δ*lon* Δ*hslV* genotype by genome sequencing (Supplementary Dataset S1) and by the absence of peptides of the three proteases in the turnover experiments of that study. Cells were grown at 37 °C in MOPS minimal medium with 0.4% (wt/vol) glucose and 9.5 mM NH₄Cl, or with 1.9 mM NH₄Cl for nitrogen limitation.

#### Proteomics

For the time course, three cultures were grown in parallel in nitrogen-limited medium and analyzed at 18 times between 3 and 24 h after inoculation. The samples of a culture were labeled as one TMTpro 18-plex and analyzed on an Orbitrap Ascend by synchronous-precursor-selection MS3 with real-time search (Erickson *et al*, 2019; Schweppe *et al*, 2020). Candidates were scored by the root-mean-square deviation of their trajectory from an idealized induction template that is flat before starvation, rises ten-fold between 5.75 and 6.75 h and is sustained thereafter. Label-free samples were analyzed by data-independent acquisition on an Orbitrap Astral or Orbitrap Eclipse. The abundances of the module proteins were inferred with CALIPER (Pujari *et al*, 2026).

#### β-galactosidase assay

Cells were starved of nitrogen either by growth in nitrogen-limited medium with 2% (wt/vol) glycerol as the carbon source until growth stopped, or by transferring cells grown to mid-log phase in complete medium to medium without nitrogen for 3 h. They were then induced with 1 mM IPTG, and β-galactosidase activity was followed in Miller units for 210 to 385 min. The rise of a strain is expressed relative to that of the wild type in the same experiment.

#### Protein half-lives and substrate assignment

Cells were grown in nitrogen-limited chemostats at a doubling time of 6 h, the feed was switched from ^14^N- to ^15^N-ammonium, and the decay of the ^14^N peptides was followed by TMTpro complement reporter ions (TMTproC; Johnson *et al*, 2021) as in our earlier survey (Gupta *et al*, 2024). Degradation rates are ln 2 divided by the apparent half-life, minus the dilution rate. By the criteria of that survey, a protein is a substrate of a pathway if it is degraded in wild type (p < 0.05), is stabilized in the knockout (p < 0.10) and loses at least 60% of its active degradation rate. For the YeaG pathway, Δ*yeaG*, Δ*yeaH* and Δ*ycgB* were pooled; the substrates of the canonical proteases were defined in the same way from wild type and Δ*clpP* Δ*lon* Δ*hslV* in the data of the earlier survey. Survival is the degradation rate of a protein in a knockout divided by its rate in the wild type of the same dataset.

#### Co-evolution screen

Each of 3,679 *E. coli* proteins was scored against YeaG by the mutual information between columns of species-paired alignments. The score of a protein is the mean of its 50 strongest inter-protein column pairs, corrected for protein-specific background and normalized for alignment depth and protein length.

#### Size-exclusion chromatography

Native lysates of nitrogen-starved wild-type cells, without added nucleotide or with ATPγS, were separated on a Superose 6 Increase column, and the fractions were analyzed by label-free mass spectrometry.

#### Structure prediction

Structures were predicted with AlphaFold 3 (Abramson *et al*, 2024) and, for comparison, with Boltz-2 (Passaro *et al*, 2025) and Chai-1 (Chai Discovery *et al*, 2024).

#### Use of artificial intelligence

Claude (Anthropic; models Opus 5, Opus 5.5, Fable 5.1, Mythos 5.1 and Mythos 5.2), run through Claude Code, was used to write and run analysis code, to analyze data, to prepare figures, to search the literature and to draft and edit the text. The authors checked the analyses and the text and are accountable for the content of the paper.

## Data, Materials, and Software Availability

The data underlying the figures are provided as Supplementary Tables S1 to S4, and the genome assemblies of the parental strain and of the triple knockout as Supplementary Dataset S1. The mass spectrometry proteomics data have been deposited to the ProteomeXchange Consortium via the PRIDE partner repository (Perez-Riverol *et al*, 2025) with the dataset identifier PXD088995. During review, the data can be accessed at the PRIDE website (https://www.ebi.ac.uk/pride) with the project accession PXD088995 and the token XfCm0wzITJgN. The analysis code and the processed tables that it reads are available at https://github.com/wuhrlab/YeaG-YeaH-YcgB-pathway.

## Acknowledgments

We thank Frederick M. Hughson for helpful discussions. This work was supported by National Institutes of Health grants R35GM128813 (M.W.) and R35GM118024 (T.J.S.), by the Princeton Catalysis Initiative (M.W.) and by National Institutes of Health training grant T32GM007388 to Princeton University.

## Author contributions

M.W. and T.J.S. designed and supervised the study and acquired funding. W.F., A.S. and E.R.C. performed experiments. M.W., W.F. and A.S. analyzed data. M.W. and W.F. wrote the manuscript with input from all authors.

## Competing interests

M.W.’s laboratory receives research support from Thermo Fisher Scientific under a joint research agreement with Princeton University, and research credits from Anthropic. The authors declare no other competing interests.

## Notes

### Summary of Updates

Text was revised, some of the panels were moved into the supplement some other panels were added.

