## Supplementary material for "A YeaG–YeaH–YcgB pathway degrades cytoplasmic proteins spared by canonical proteases in nitrogen-starved *Escherichia coli*": Dataset_S1: README.txt

Supplementary Dataset S1. Genome assemblies of Escherichia coli NCM3722 and of NCM3722 delta-clpP delta-lon::kan delta-hslV
(the triple protease knockout whose protein turnover data are re-analyzed in this study).

Genomic DNA of both strains was sequenced with long reads and assembled and annotated by Plasmidsaurus (order PDDR88,
results of 13 and 14 June 2024). Files per strain: assembly (.fna), annotation (.gff3 and .tsv) and the sequencing summary.

NCM3722_parent/   (sample name of the order: PDDR88_1_NCM3722_gDNA)
    contig_1: 4,672,713 bp
    contig_2: 67,408 bp
NCM3722_dclpP_dlon_dhslV/   (sample name of the order: PDDR88_2_NCM3722___ClpP__Lon__HslV__gDNA)
    contig_2: 67,408 bp
    contig_1: 4,671,515 bp

differences_between_the_assemblies.tsv: every difference found between the two assemblies when all 31-mers of both
strands are compared (consensus level). Three further runs of differing 31-mers are the points at which the circular
contigs were opened and are not differences. No 31-mer of the wild-type clpP, lon or hslV coding sequence occurs
anywhere in the assembly of the knockout. Raw reads are not part of this dataset.
