## supplementary_information for "A YeaG–YeaH–YcgB pathway degrades cytoplasmic proteins spared by canonical proteases in nitrogen-starved *Escherichia coli*"

#### Supplementary Methods

##### Strains and growth conditions

All experiments used *Escherichia coli* NCM3722 and derivatives. Δ*yeaG* was made by P1 transduction from the Keio collection (Baba *et al*, 2006), the other single-gene deletions by lambda Red recombineering (Datsenko & Wanner, 2000), and the chromosomal point mutants *yeaG*(K116A) and *yeaG*(K426A) by scarless Cas9-assisted recombineering (Reisch & Prather, 2015). The deletions of *yeaG*, *yeaH* and *ycgB* and the point mutations were verified by sequencing, the other deletions by the size of the PCR amplicon. Unless stated otherwise, cells were grown at 37 °C in MOPS minimal medium with 0.4% (wt/vol) glucose and 1.32 mM $K_2HPO_4$, with 9.5 mM $NH_4Cl$ (complete medium) or 1.9 mM $NH_4Cl$ (nitrogen-limited medium).

##### Construction of the Δ*clpP* Δ*lon* Δ*hslV* strain

The strain was constructed in this laboratory, entirely in the NCM3722 background. The alleles Δ*clpP*::kan, Δ*hslV*::kan and Δ*lon*::kan of the Keio collection (Baba *et al*, 2006) were first moved into NCM3722 by P1 transduction (Thomason *et al*, 2007). The Δ*clpP* Δ*hslV* double mutant was built by excising the cassette of Δ*clpP*::kan with FLP recombinase from pCP20 (Cherepanov & Wackernagel, 1995; Datsenko & Wanner, 2000), transducing Δ*hslV*::kan and excising again. Because *clpP* and *lon* are co-transduced by P1, Δ*lon*::kan was then introduced by lambda Red recombineering with pKD46 (Datsenko & Wanner, 2000), using the *lon*::kan region amplified from NCM3722 Δ*lon*::kan, and backcrossed by P1 transduction into a plasmid-free Δ*clpP* Δ*hslV* recipient. The deletions were confirmed by colony PCR and on a long-read genome assembly of the final strain (Plasmidsaurus; Supplementary Dataset S1): *clpP* and *hslV* are each replaced by an FRT scar and *lon* by the kanamycin-resistance cassette, and the only other difference from the parental assembly is an IS1 insertion between *tabA* and *yjgL*.

##### Nitrogen-starvation time course

Starter cultures from single colonies were grown to an $OD_{600}$ of about 0.5 and diluted 1:250 into 2.5 L of nitrogen-limited medium (time zero), in three cultures grown in parallel. Samples were flash-frozen and lyophilized; 18 samples taken between 3 and 24 h after dilution were analyzed. Growth ceased at 6.25 h in all three cultures, which we take as the onset of nitrogen starvation. The 18 samples of a culture were labeled as one TMTpro 18-plex, pooled and fractionated by high-pH reversed-phase chromatography into 24 fractions.

#### Sample preparation and mass spectrometry

**Sample preparation.** Lyophilized cells were lysed by sonication in 6 M guanidine hydrochloride, 50 mM HEPES (pH 7.2) and 2% CTAB with protease and phosphatase inhibitors. Cysteines were reduced with 5 mM DTT (60 °C, 15 min) and alkylated with 10 mM N-ethylmaleimide (room temperature, 20 min). Proteins were precipitated with chloroform–methanol, redissolved in 6 M guanidine hydrochloride with 10 mM EPPS (pH 8.5), and digested with Lys-C (1:100, wt/wt; overnight at room temperature) at 2 M guanidine hydrochloride and then with trypsin (1:100, wt/wt; 16 h at 37 °C) at 0.5 M. Label-free samples were analyzed at this stage; size-exclusion fractions were reduced, alkylated and digested by the same steps. For multiplexed samples, peptides were labeled with TMTpro reagents (200 µg per 100 µg of peptide, 2 h at room temperature) and the reaction was quenched with 5% hydroxylamine before pooling.

**Acquisition.** Peptides were separated on a Vanquish Neo with an Aurora Series emitter column (25 cm × 75 µm, 1.6 µm C18; IonOpticks) at 350 nL/min, in gradients of acetonitrile with 0.1% formic acid and 2% DMSO. The time course was acquired on an Orbitrap Ascend by synchronous-precursor-selection MS3 with real-time search (Erickson *et al*, 2019; Schweppe *et al*, 2020): MS1 spectra at 120,000 resolution, CID MS2 spectra in the ion trap, searched in real time against the *E. coli* K-12 proteome, and HCD MS3 spectra of five fragment ions in the Orbitrap at 45,000 resolution. Chemostat samples were acquired on the same instrument with complementary-ion quantification (TMTproC; Johnson *et al*, 2021), essentially as in our earlier survey (Gupta *et al*, 2024), with MS2 spectra recorded in the Orbitrap at 45,000 resolution. Label-free samples were acquired by data-independent acquisition: the size-exclusion fractions and the label-free time course on an Orbitrap Astral (MS1 at 240,000 resolution; MS2 in 2 m/z windows over m/z 380–980; 33- or 70-min methods), and the knockout set on an Orbitrap Eclipse (MS1 at 120,000 resolution; 75 MS2 windows of 8 m/z over m/z 350–950 at 15,000 resolution; 70-min method).

**Data processing.** Spectra of the labeled experiments were assigned with SEQUEST (Eng *et al*, 1994) through the Gygi Lab GFY pipeline as in the earlier survey (Gupta *et al*, 2024): searches against an *E. coli* K-12 proteome with common contaminants and reversed decoys, with a precursor tolerance of 20 ppm, Lys-C and trypsin specificity at both peptide ends and N-ethylmaleimide on cysteine as a fixed modification, were filtered to a 1% false-discovery rate at the peptide level by linear discriminant analysis and then at the protein level. Data-independent acquisitions were processed with DIA-NN (versions 2.2.0 to 2.7.0; Demichev *et al*, 2020) against spectral libraries predicted from the UniProt reference proteome of *E. coli* K-12 MG1655 (UP000000625): tryptic peptides of 7 to 30 residues with at most one missed cleavage, N-ethylmaleimide on cysteine as a fixed and methionine oxidation as a variable modification, match-between-runs, and filters of 1% q-value for precursors and protein groups. In the size-exclusion fractions a protein was assigned a quantity only if at least three of its precursors passed these filters in that fraction. For the knockout set, protein quantities are DIA-NN's gene-level MaxLFQ values (Cox *et al*, 2014) from unique peptides.

**Abundance of the module proteins (Fig. 7A).** The samples of one culture of the time course (34 samples, 3 to 51 h) were measured label-free, one injection each and each run searched on its own; the library for these runs was predicted from a database of *E. coli* K-12 proteins with common contaminants and the UPS2 standard proteins. Protein abundances, as fractions of all protein molecules, were inferred with CALIPER (Pujari *et al*, 2026), which infers the abundances of all proteins of a run in one hierarchical Bayesian model from detected and missing peptides, with peptide response factors predicted from sequence, and reports posterior medians with 95% credible intervals. Copies of YeaH and of YcgB per six YeaG are six times the ratio of each to YeaG within a run.

#### Analysis of the time course

Protein abundances were calculated per replicate from the reporter-ion signal-to-noise of peptide-spectrum matches unique to one protein with a summed signal-to-noise of at least 100; 2,580 proteins had signal in every channel of all three replicates. Each protein was divided by its mean over the 18 channels and each channel by its median over proteins, and the $\log_2$ values of the three replicates were averaged. Fold changes are relative to each protein's pre-onset baseline, the geometric mean of the six samples from 3 to 5.75 h.

Trajectories were clustered by k-means ($k = 5$) on $\log_2$ relative abundance. Regulon membership was taken from RegulonDB release 13.5 (Salgado *et al*, 2024), and ribosomal proteins were defined by gene name (*rpl*, *rps*, *rpm*). Enrichment of regulons in clusters was tested by one-sided hypergeometric test with Benjamini–Hochberg correction.

Candidates were scored by the root-mean-square deviation of their trajectory, in $\log_2$ fold change over baseline, from an idealized induction template: no change up to 5.75 h, a rise to ten-fold over the four samples from 6.0 to 6.75 h, linear in $\log_2$, and ten-fold thereafter. Robustness to the shape of the template was assessed with steps to ten-fold at 6.0 h or at 7.0 h. The candidate set was assembled from UniProt annotation (export of 18 September

2026). It started from the 114 cytoplasm-facing proteins with a MEROPS cross-reference (Rawlings *et al*, 2018) or an annotated AAA+ Pfam domain; AAA+ proteins with another assigned function, such as transcriptional activators and DNA-repair ATPases, and named proteins without a MEROPS identifier of a characterized peptidase were removed, which left 70.

#### Subcellular assignment

Subcellular location was assigned from UniProt annotation. Proteins with a signal peptide, a lipoprotein annotation or a location comment naming an extracytoplasmic compartment were called exported; proteins with a transmembrane segment and no signal peptide were assigned to the inner membrane and oriented by their topology annotation; all other proteins were called cytoplasm-facing. In the figures, cytoplasm comprises the cytoplasm-facing class and inner-membrane proteins oriented toward the cytoplasm, membrane the other inner-membrane proteins, and periplasmic or exported the exported class.

#### Endogenous β-galactosidase assay

Cells were starved of nitrogen in one of two ways: an overnight culture in MOPS minimal medium with 2% (wt/vol) glycerol, 1.32 mM $K_2HPO_4$ and 9.5 mM $NH_4Cl$ was diluted 1:250 into the same medium with 1.9 mM $NH_4Cl$ and grown at 37 °C until growth stopped, or cells grown to mid-exponential phase in complete MOPS minimal medium (0.4% (wt/vol) glucose, 9.5 mM $NH_4Cl$) were harvested, resuspended in the same medium without nitrogen and incubated at 37 °C for 3 h. β-galactosidase was then induced with 1 mM IPTG, and samples were taken at induction and at three or more later times, the last 210 to 385 min after induction. Cells from 1 mL of culture were permeabilized with CTAB and sodium deoxycholate and incubated with ONPG at 30 °C, and the reaction was stopped with $Na_2CO_3$; activity is given in Miller units. The rise of a strain is its activity at the last sample minus that at induction, and is expressed relative to the rise of the wild type in the same experiment. Eight experiments on separate days are reported, each with wild type and Δ*yeaG* in three technical replicates; the experiment is the unit of replication.

#### $^{15}N$ chemostat labeling and half-lives

Cells were grown to steady state in nitrogen-limited chemostats (300 mL, 37 °C, nitrogen-limited medium, doubling time 6 h) on $^{14}N$-ammonium, and the feed was switched to $^{15}N$-ammonium after eight generations. Samples were taken before the switch and at seven times between about 1.5 and 28 h after it, and were labeled with TMTpro. Wild type,

Δ*yeaG*, Δ*yeaH*, Δ*ycgB* and *yeaG*(K426A) were measured in two replicates, in separate vessels, and *yeaG*(K116A) in one. Apparent half-lives were fitted to the decay of the $^{14}N$ pseudo-monoisotopic peak with the pipeline of the earlier survey (Gupta *et al*, 2024). Half-lives of 8 h or more, and fits without detectable decay, were set to 8 h. Degradation rates are ln 2 divided by the half-life, minus the dilution rate, ln 2/6 h, with negative rates set to zero.

#### Substrate assignment and attribution between the two pathways

Substrates were defined by the criteria of the earlier survey (Gupta *et al*, 2024). A protein is a substrate of a pathway if it is degraded in wild type (one-tailed *t*-test against the 6 h dilution half-life, $p < 0.05$), is stabilized in the knockout (pooled-variance one-tailed *t*-test, $p < 0.10$) and loses at least 60% of its active degradation rate. For the YeaG pathway, Δ*yeaG*, Δ*yeaH* and Δ*ycgB* were pooled as six replicates of one perturbation; for the canonical proteases, the criteria were applied to wild type against Δ*clpP* Δ*lon* Δ*hslV* in the data of the earlier survey. Proteins are assigned to neither pathway if they pass neither set of criteria even with both p-value thresholds doubled. Every quantity reported for the YeaG pathway is from Δ*yeaG* alone. False-discovery rates were estimated from the rate at which periplasmic and exported proteins, which cannot be substrates of a cytoplasmic pathway, pass the criteria. Disorder is the fraction of residues with a pLDDT below 70 in the AlphaFold Database model of a protein (release v6) and was compared between sets by two-sided Mann–Whitney test; proteins that degrade without YeaG are those degraded in wild type that do not pass the criteria of the YeaG pathway even with both p-value thresholds doubled.

A protein entered the comparisons of Fig. 5A, C and E–G if it had a degradation rate in wild type, Δ*clpP*, Δ*lon*, Δ*hslV* and Δ*clpP* Δ*lon* Δ*hslV* of the earlier survey and in wild type, Δ*yeaG*, Δ*yeaH* and Δ*ycgB* of this study (996 proteins). Survival, the fraction of a protein's wild-type degradation left by a knockout, is its rate in the knockout divided by its rate in the wild type of the same dataset. It was analyzed for the 697 proteins with a wild-type rate above 0.005 $h^{-1}$ in both datasets, by Spearman correlation and by partial rank correlation controlling for the two wild-type rates.

For the partition (Fig. 5G), with $a$ the survival of a protein in Δ*clpP* Δ*lon* Δ*hslV* and $b$ its survival in Δ*yeaG*, each limited to 0 to 1, the share of the canonical proteases is $(1 - a)(1 + b)/2$, the share of the YeaG pathway is $(1 - b)(1 + a)/2$ and the share of neither is $ab$, so that degradation removed by both deletions is split equally. Shares were summed over proteins with equal weights or weighted by mass flux, the product of molecular weight, cellular concentration (Gupta *et al*, 2024) and wild-type degradation rate, for the 690 proteins with a concentration. The mass flux left by a knockout is the flux summed over every protein with a rate in both strains (2,272 proteins for the triple knockout and 1,850 for Δ*yeaG*), in the knockout divided by that in wild type (Gupta *et al*, 2024).

For Supplementary Fig. S3B, the dilution rate of each run of the earlier survey was estimated as ln 2 divided by the median half-life of 447 reference proteins, those with a degradation rate below 0.005 $h^{-1}$ in wild type, and the rate of each protein in a run was divided by the mean of its rates in the two wild-type runs. For Supplementary Fig. S3C, proteins were grouped by the protease assignments of the earlier survey, and the fraction of active degradation removed by Δ*yeaG* was calculated as for substrate assignment. For Supplementary Fig. S3A, every UniProt keyword carried by at least 12 of the 697 proteins and absent from at least 12 was tested for a difference in survival in Δ*yeaG* by two-sided Mann–Whitney test against all other proteins, with Benjamini–Hochberg correction; ribosomal proteins were set aside and tested separately.

**Batch starvation of Δ*ftsH*.** Figure 5D uses four multiplexed TMTproC proteomes of Gupta *et al* (2024; PRIDE PXD042444): Δ*ftsH* and its parent strain, each sampled six times after transfer to nitrogen-free medium, in two experiments. For each run, proteins with at least two peptide-spectrum matches and signal in all six samples were kept. The change over starvation is the mean $\log_2$ signal of the last three samples minus that of the first three, minus the median change of cytoplasmic proteins in neither set. The two experiments were averaged for the 1,084 proteins quantified in all four runs. Sets were compared by two-sided Mann–Whitney test.

#### Tests of the substrate sets in independent data

**Knockout set.** Wild type, Δ*yeaG*, Δ*yeaH*, Δ*ycgB*, *yeaG*(K116A) and *yeaG*(K426A) were grown as for the time course in three 20 mL cultures each and harvested 9.5 h after dilution into nitrogen-limited medium. For each protein quantified in at least two wild-type runs, $\log_2$ abundance was expressed relative to the mean of the wild-type runs. The score of a set in a run is the median over the set minus the median over all proteins, and each strain was compared with wild type on its run scores by Welch's *t*-test (n = 3 against 3); the exact probability that the three wild-type runs score below all fifteen mutant runs by chance is 1 in 816. As a null, 20,000 sets matched to the substrates in deciles of wild-type abundance, or of wild-type half-life, were drawn from the proteins assigned to neither pathway.

**Carbon starvation and other limitations.** Wild type and Δ*yeaG* were also harvested after 3 h in medium without glucose and scored in the same way. For the carbon run-out of Manzanarez *et al* (2026), the $\log_2$ change of each protein between 1.5 and 24 h after glucose exhaustion in Δ*yeaG* minus that in wild type was compared between the YeaG-pathway substrates and the proteins assigned to neither pathway by two-sided Mann–Whitney test. Half-lives in carbon-, phosphate- and nitrogen-limited chemostats were taken from the earlier survey (Gupta *et al*, 2024).

**Δ*sdsR* proteome.** The deposited protein table of McQuail *et al* (2024; PRIDE PXD045656; wild type, Δ*sdsR*, Δ*oxyS*, Δ*zbiJ* and Δ*hfq*, three replicates each, 24 h after ammonium exhaustion) and the authors’ differential-expression tables for protein and mRNA were used as published. The pairing of SdsR with the 5′ untranslated region of *ycgB* is from the Hfq RIL-seq interaction tables of that study (its Supplementary Data 2), where the chimera is listed in all three replicates of both nitrogen-starved conditions. The substrate classes, without the module proteins and the proteins that are substrates of both pathways, were compared with the proteins in neither substrate set by two-sided Mann–Whitney test. The Δ*sdsR* change was correlated (Spearman) with the $\log_2$ ratio of a protein’s half-life in Δ*yeaG* to that in wild type. Replicate-level scores are class medians relative to the median of the other proteins in each channel.

#### Co-evolution screen

Each of 3,679 *E. coli* proteins was scored against YeaG. Species-annotated alignments were built for the reviewed UniProt *E. coli* K-12 proteome (UniProt Consortium, 2025) with the MMseqs2-GPU pipeline of AlphaFast (Steinegger & Söding, 2017; Kallenborn *et al*, 2025; Perry *et al*, 2026). One sequence was kept per taxon, and two alignments were paired on the taxa present in both; proteins sharing fewer than 250 taxa with YeaG, YeaH or YcgB were not scored, and at most 2,000 shared taxa, drawn at random, were used. Sequences were weighted by the inverse of the number of sequences within 80% identity, and mutual information between columns of the two proteins was computed with the average product correction (Dunn *et al*, 2008). The raw score of a protein is the mean of its 50 strongest inter-protein column pairs. From it we subtracted the protein’s mean raw score against 24 anchor proteins drawn at random from the deepest quarter of alignments, and expressed the result as a robust z-score relative to the 300 proteins nearest in log alignment depth and log length. Proteins were ranked on this normalized score. Reciprocity was tested by scoring all proteins against YeaH and against YcgB. Co-evolution and co-induction were compared on the 2,466 proteins with both scores. The annotated peptidases are the 58 proteins with both scores and a MEROPS identifier of a characterized peptidase, without DacA and AbgA, which do not act on proteins.

For co-occurrence, all UniProtKB entries carrying the Pfam family of YeaG (PF06798), YeaH (PF04285) or YcgB (PF04293) were retrieved on 13 October 2026 and reduced to distinct organisms. Co-occurrence is the fraction of organisms carrying one family that also carry another, with an unrelated family (CoxG, PF06240) as comparator. Gene neighborhood was scored, in organisms with exactly one member of each family, as the difference between the ordered locus numbers of the genes; for two genes placed at random among 4,000 loci, the probability of a difference of at most ten is 0.5%.

#### Native size-exclusion chromatography

Wild-type cultures were grown in nitrogen-limited medium and harvested 8.25 h (first separation) or 9.5 h (second separation) after inoculation. For the first separation, cells were lysed by sonication in 10 mM Tris-HCl (pH 7.5), 50 mM NaCl, 2.5 mM $MgCl_2$, 0.5 mM $CaCl_2$ and 0.5 mM $MnCl_2$ with DNase I, RNase I, lysozyme and protease and phosphatase inhibitors, without added nucleotide. For the second, cells were lysed with detergent (BugBuster, 0.5% CHAPS and 0.003% Tween-20) in the same buffer with 5 mM ATPγS, and the column was equilibrated with 0.5 mM ATPγS. Cleared lysates were separated on a Superose 6 Increase 10/300 GL column at 0.5 mL/min into fractions of 0.5 mL (50 fractions, and 65 fractions numbered 2 to 66), which were analyzed by label-free mass spectrometry. Elution profiles were built from precursor quantities, after dividing out a loading scale per fraction estimated from the neighboring fractions. Apparent masses were assigned from a calibration on 21 reference complexes of 24 to 900 kDa, with a precision of 1.3-fold.

#### Structure prediction and analysis

Structures were predicted with AlphaFold 3 (Abramson *et al*, 2024) run through AlphaFast (Perry *et al*, 2026), with three seeds by five diffusion samples (fifteen models) unless stated otherwise, and for comparison with Boltz-2 (version 2.1.1; Passaro *et al*, 2025; Wohlwend *et al*, 2024) and Chai-1 (chai_lab 0.6.1; Chai Discovery *et al*, 2024), five models each. Alignments were built with the pipeline of the co-evolution screen or, for the YeaG dimer and the YcgB–YeaH heterodimer, were those returned by the AlphaFold Server.

The YeaG dimer (Fig. 2D) was predicted with two ATP and two $Mg^{2+}$ (ten models); distances are the smallest distances between non-hydrogen atoms in the top-ranked model. The YcgB–YeaH interface (Fig. 4F) was scored on fifteen models without ligands, by the median interface predicted TM-score (ipTM) and the median of the smallest predicted aligned error between the two chains. The AlphaFold 3 and Boltz-2 models were compared after superposition on YcgB (PyMOL), as the displacement of the Cα atoms of YeaH; interface residues of YeaH are those with a Cα atom within 8 Å of a Cα atom of YcgB. The assembly of Fig. 7B was predicted from six YeaG, one YeaH and one YcgB with six ATP, six $Mg^{2+}$, one $Zn^{2+}$ and one $Mn^{2+}$. It was superimposed on $NorQ_6:NorD_1$ (PDB 9QHD) and on the TpkB hexamer (PDB 9XIQ) through the AAA+ ring, by structural alignment of one subunit (PyMOL, cealign) followed by alignment of the ring centers and axes.

For the metal site of YcgB (Fig. 7C), YcgB was predicted with YeaH, one $Zn^{2+}$ and one $Mn^{2+}$ in the three architectures. The site ion is the ion nearest the carboxylate oxygens of E95 and E283 and the imidazole nitrogens of H122 and H127, and a residue was counted as coordinating when one of these atoms lay within 2.8 Å of that ion. The sites of *E. coli* YcgB and of *Thermus thermophilus* Q5SK11, predicted alone with one $Mn^{2+}$, were superimposed on the Cα atoms of the four site residues.

To ask whether partners engage the metal-ion-dependent adhesion site (MIDAS) of YeaH, YeaH was co-folded with each of 446 *E. coli* proteins of at most 800 residues, with one $Mn^{2+}$ and one $Mg^{2+}$ (five models). These were the proteins quantified in wild type and in all three deletion strains with a wild-type degradation rate above 0.05 $h^{-1}$ (161) and the further proteins whose rate fell by more than the median fall of the proteome in each of Δ*yeaG*, Δ*yeaH* and Δ*ycgB* (285). A partner was counted as engaging the site when, in the top-ranked model, a carboxylate oxygen of one of its aspartates or glutamates lay within 2.6 Å of an ion within 2.8 Å of D256, S258, S260 or T315. Groups were compared by Fisher's exact test.

The columns of YeaH were ranked by Shannon entropy in its alignment. Per-column identity of YcgB (Supplementary Fig. S7) is the fraction of rows carrying the *E. coli* residue among the rows with a residue at that position, over the two alignments that the pipeline builds for YcgB, of UniRef90 and metagenomic sequences and of species-annotated UniProtKB sequences, taken together (18,491 rows).

### Supplementary Figures

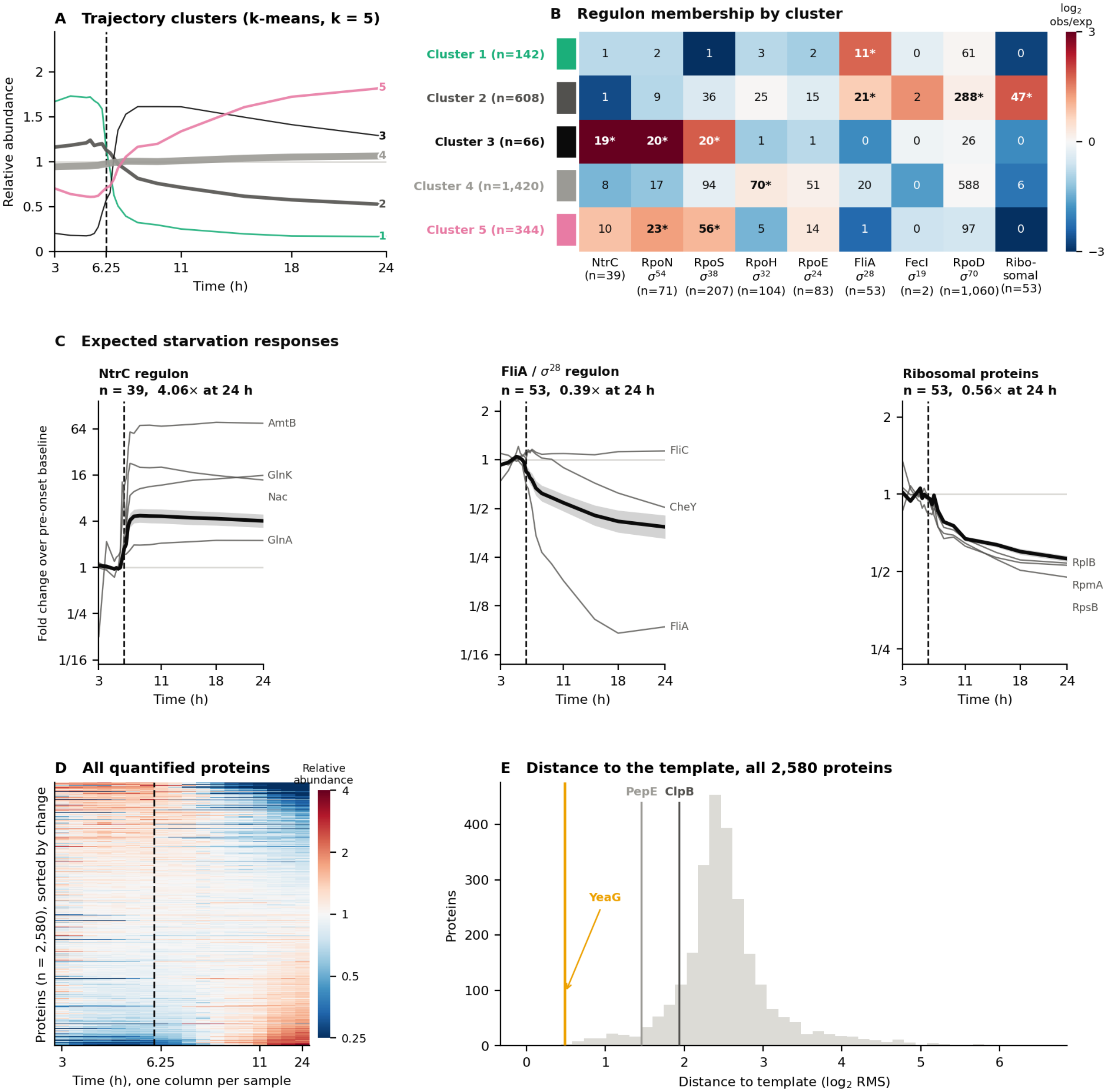


**Supplementary Figure S1. Nitrogen starvation remodels the proteome broadly, in a fast nitrogen-specific response and a slower general stress response, and few proteins follow the induction template as closely as YeaG.** (**A**) k-means clustering of the 2,580 trajectories of (D) (k = 5, fixed seed, 50 initializations). Cluster means are shown as relative abundance, each protein divided by its own mean across the 18 sampled time points, with line width proportional to the number of proteins; dashed line, onset of nitrogen starvation at 6.25 h. YeaG, YeaH and YcgB fall in cluster 3. (**B**) Regulon membership by cluster. Each cell gives the number of proteins of that regulon assigned to that cluster; color, $\log_2$(observed/expected) against the full quantified set; asterisk, enrichment at Benjamini–Hochberg $q < 0.05$ by one-sided hypergeometric test. Quantified set sizes are given beneath each column. Cluster 2 carries 47 of the 53 quantified ribosomal proteins ($q = 2\times10^{-22}$); cluster 3 carries 19 of 39 NtrC targets, 20 of 71 RpoN targets and 20 of 207 RpoS targets ($q = 4\times10^{-20}$, $9\times10^{-16}$ and $7\times10^{-7}$); cluster 5 carries 56 of 207 RpoS targets ($q = 3\times10^{-7}$). Because 37 of the 39 NtrC targets are transcribed by $\sigma^{54}$, the NtrC and RpoN enrichments are not independent of one another; $\sigma^{70}$ accounts for 1,060 of the 2,580 quantified proteins, so its enrichment in cluster 2 reflects the housekeeping background. (**C**) Three reference protein sets, as fold change over each protein's own pre-onset baseline, the geometric mean of the six time points from 3 to 5.75 h, on a logarithmic scale. Thick line, geometric mean ± SEM across the proteins of each set; thin lines, named members. NtrC regulon, n = 39; FliA/$\sigma^{28}$ regulon, n = 53; ribosomal proteins, n = 53. Dashed line, onset at 6.25 h. (**D**) Relative abundance of the 2,580 proteins quantified in all three replicates, one row per protein, ordered by the change between onset and 24 h. Dashed line, onset at 6.25 h. (**E**) Distance to the induction template (Fig. 1B), as root-mean-square deviation in $\log_2$ units, for all 2,580 proteins. YeaG lies at 0.49; vertical lines mark PepE, the fifth-closest candidate, and ClpB, the tenth-closest.

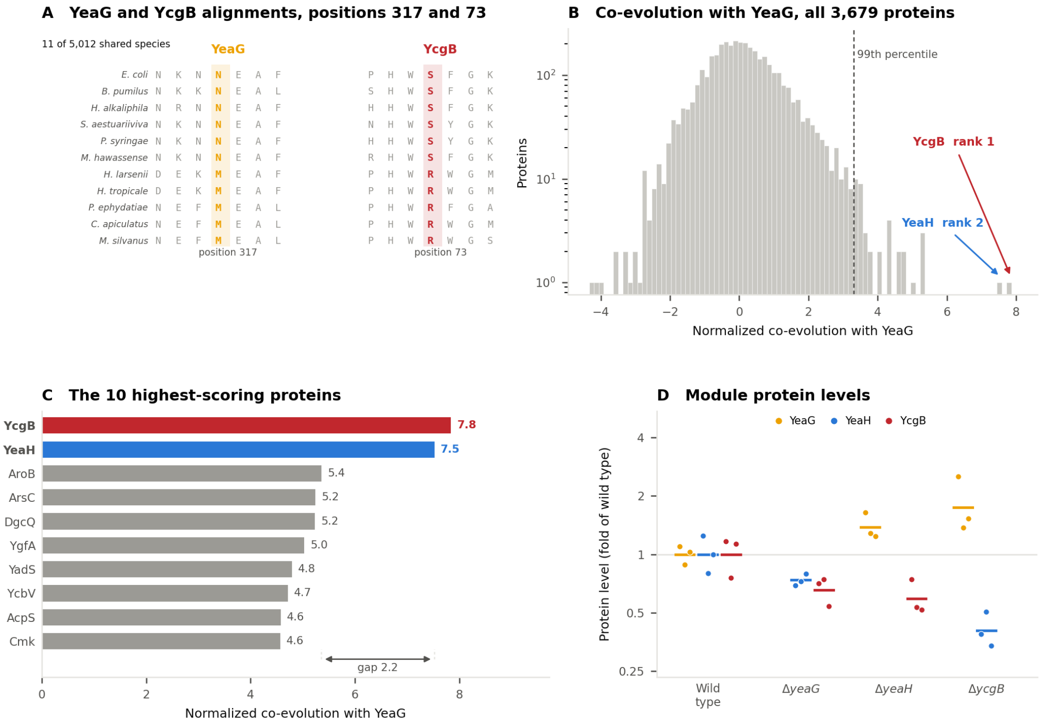


**Supplementary Figure S2. YcgB and YeaH are the two highest-scoring proteins by co-evolution with YeaG, and the level of each depends on the other.** (**A**) Example of a species-paired alignment, for YeaG and YcgB; 11 of the 5,012 shared species are shown. Highlighted, the column pair with the highest mutual information, YeaG position 317 against YcgB position 73. A protein's score is the mean of its 50 strongest column pairs. (**B**) Normalized co-evolution with YeaG for all 3,679 proteins. (**C**) The ten highest-scoring proteins; ArsC, YadS and YcbV were not quantified in the time course and are absent from Fig. 4B. (**D**) YeaG, YeaH and YcgB in wild type and in the three deletion strains, measured label-free, as fold of the wild-type mean; points, the three runs of a strain; bars, their mean; the deleted protein of a strain is not shown.

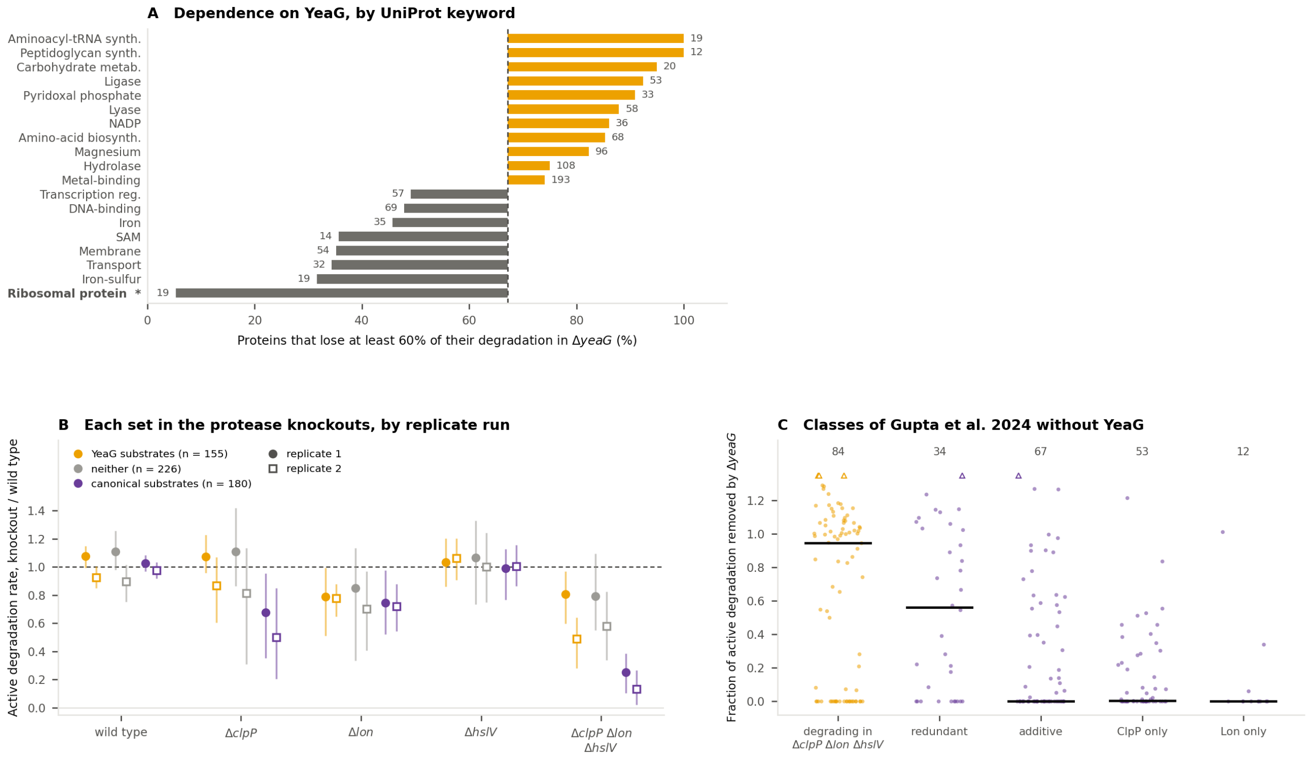



**Supplementary Figure S3. Dependence on YeaG is highest among metabolic enzymes and among the proteins that are still degraded without ClpP, Lon and HslV.** (**A**) UniProt keywords whose proteins differ from all others in the degradation left in Δ*yeaG* ($q < 0.05$), as the share of each keyword's proteins that lose at least 60% of their degradation in Δ*yeaG*; gold, above the share among all proteins (dashed line); gray, below. Numbers, proteins per keyword; asterisk, tested separately. (**B**) Active degradation rate of the substrate sets of Fig. 5 in each protease-knockout run of the earlier survey (Gupta *et al*, 2024), relative to wild type; marker, median; bar, interquartile range. (**C**) Fraction of active degradation removed by Δ*yeaG* for the protein classes of the same survey; gold, the class still actively degrading in Δ*clpP* Δ*lon* Δ*hslV*; purple, the classes assigned to the canonical proteases. One point per protein; open triangles, values above 1.3; line, median; numbers, proteins.

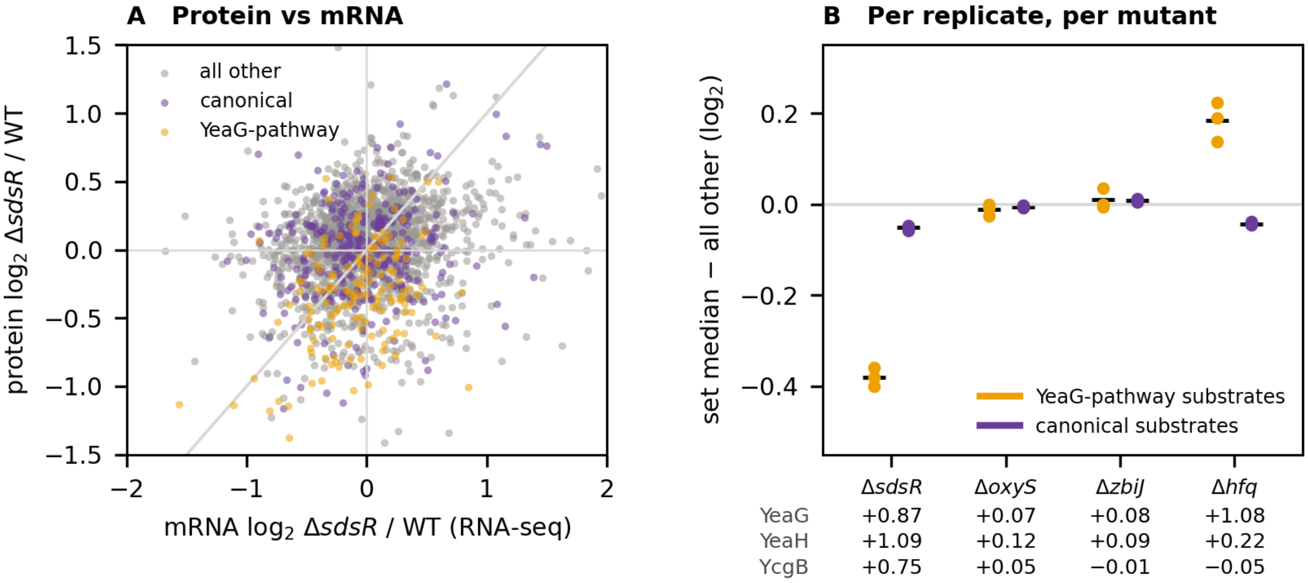


| | Δ*sdsR* | Δ*oxyS* | Δ*zbiJ* | Δ*hfq* |
| --- | --- | --- | --- | --- |
| YeaG | +0.87 | +0.07 | +0.08 | +1.08 |
| YeaH | +1.09 | +0.12 | +0.09 | +0.22 |
| YcgB | +0.75 | +0.05 | −0.01 | −0.05 |

**Supplementary Figure S4. The fall of YeaG-pathway substrates without SdsR is post-transcriptional and is not seen in the other mutants of the experiment.** Re-analysis of the proteome of Δ*sdsR* MG1655 after 24 h of nitrogen starvation (McQuail *et al*, 2024; PRIDE PXD045656), scored against the Fig. 5 substrate classes as in Fig. 6. (**A**) Protein change against mRNA change (RNA-seq of the same strains, DESeq2) for YeaG-pathway substrates (gold), canonical-protease substrates (purple) and all other quantified proteins (gray); diagonal, equality. (**B**) Replicate-level set scores from the deposited TMT channels, median of the set minus the median of all other proteins in each channel, for each mutant in the plex; the $\log_2$ changes of YeaG, YeaH and YcgB in each mutant are given beneath. Δ*hfq* is pleiotropic and shown for contrast only.

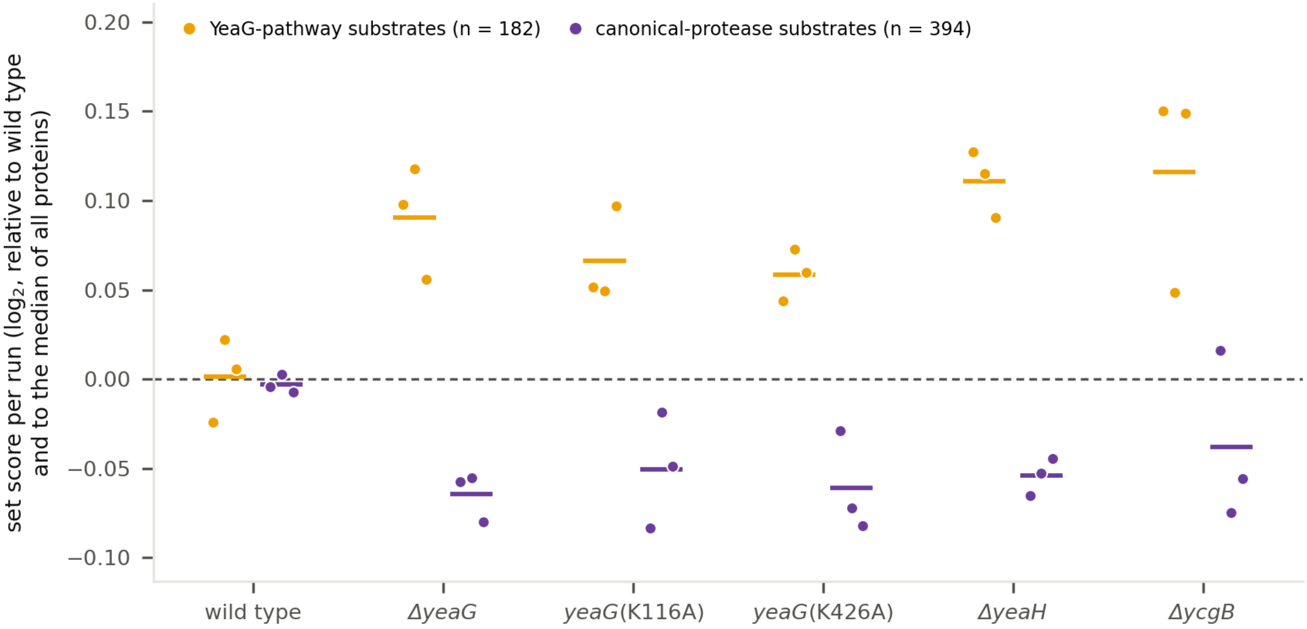


**Supplementary Figure S5. YeaG-pathway substrates are higher in every strain that lacks module function.** Label-free data-independent acquisition of wild type, Δ*yeaG*, *yeaG*(K116A), *yeaG*(K426A), Δ*yeaH* and Δ*ycgB* at one time point of nitrogen starvation, three runs per strain. Each point is one run: the median $\log_2$ abundance of a set, each protein relative to its wild-type mean, minus the same median over all 2,468 proteins quantified in at least two wild-type runs; bars, means of the three runs. Gold, YeaG-pathway substrates (n = 182); purple, canonical-protease substrates (n = 394). The sets are those of Fig. 5 unchanged and so contain the module proteins themselves (YeaG in the YeaG-pathway set, YeaH and YcgB in the canonical set); leaving them out changes no shift by more than 0.006.

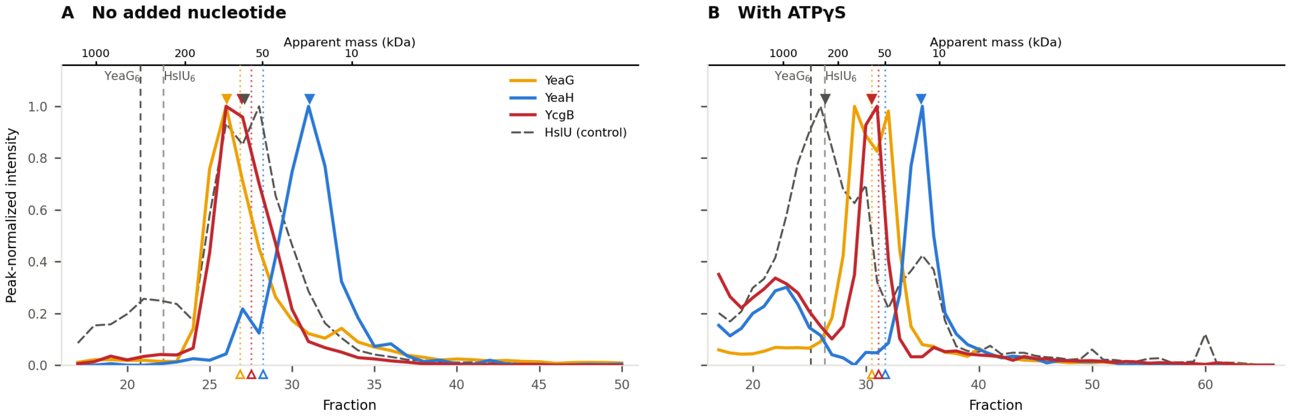


**Supplementary Figure S6. No YeaG ring is detected in native lysate, with or without ATPγS.** Native size-exclusion chromatography–mass spectrometry (SEC–MS) of nitrogen-starved wild-type lysate on Superose 6 Increase. (**A**) Without added nucleotide (fractions 17 to 50). (**B**) A second lysate with ATPγS (fractions 17 to 66). The void fractions are not drawn. Profiles have the per-fraction loading scale divided out and are divided by their maximum. Filled triangles mark the main peak, open triangles and dotted lines the monomer mass, and the dashed lines where a YeaG hexamer and an HslU hexamer would elute on the calibration of that run (21 reference complexes). HslU (gray, dashed) is the positive control for the nucleotide.

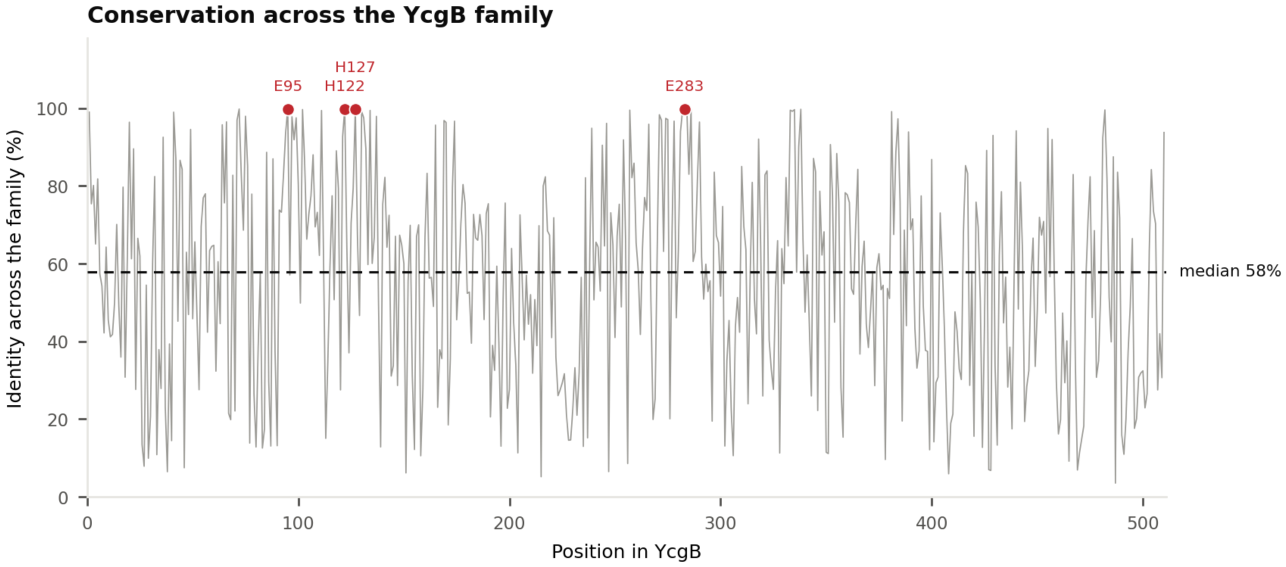


**Supplementary Figure S7. The four residues of the predicted metal site are conserved across the YcgB family.** Per-column identity across the two YcgB family alignments taken together (18,491 rows), by position in *E. coli* YcgB. Dashed line, the median over all positions (58%); red points, the four site residues E95, H122, H127 and E283.

#### Supplementary Tables

Supplementary Tables S1 to S4 are provided as separate Excel files; each has a README sheet that describes its columns and their sources.

**Supplementary Table S1.** Proteome time course of nitrogen starvation (2,580 proteins, 18 time points).

**Supplementary Table S2.** Apparent protein half-lives in nitrogen-limited chemostats, per strain and replicate.

**Supplementary Table S3.** Co-evolution of every *E. coli* protein with YeaG (3,679 proteins).

**Supplementary Table S4.** Substrate classes: the YeaG pathway and the canonical proteases, by one procedure on both datasets.

**Supplementary Dataset S1.** Genome assemblies of NCM3722 and of NCM3722 Δ*clpP* Δ*lon*::kan Δ*hslV*, with their annotation, and the differences between the two assemblies.

#### Figure credits

Fig. 1A, workflow drawing: Created in BioRender. Ferguson, W. (2026) https://BioRender.com/6g8vhtq
